# Inference of Dendrite Dynamics: the BRANCH suite

**DOI:** 10.64898/2026.12.11.773244

**Authors:** Marc-Eric Perrin, Yan Plotze, Claire Bertet, Maximilien Courgeon, Thomas Lecuit, Jean-François Rupprecht

## Abstract

The morphogenesis of biological branching networks is a dynamic process in which complex architectures emerge from the collective behavior of individual branches. Although live imaging provides direct access to these local branch dynamics, their quantitative analysis remains challenging, partly due to limitations of existing segmentation and tracking methods. Here, we introduce BRANCH (Branch Reconstruction, Association, Nascence, Chronology and Hierarchy), a modular framework that exploits the complementary information provided by spatial organization and temporal dynamics to reconstruct evolving networks, track individual branches, identify branch initiation events, estimate local branch age, and resolve topological ambiguities. Using developing *Drosophila* sensory neurons, we demonstrate the advantages of this approach over existing and baseline methods. Beyond improving segmentation and tracking, BRANCH opens new possibilities for investigating how local branch dynamics shape global architecture across a broad range of developing networks, including dendritic arbors, fungal hyphae, and vascular, lymphatic, or tracheal networks.

---

The development of biological branching networks involves a wide range of local branch behaviors, including branch initiation, elongation, retraction, and stabilization, which collectively shape their global architecture. For example, tissue geometry controls where branches initiate in mammary cultures [1], and smooth muscle differentiation shapes lateral branches in the developing mouse lung [2]. Understanding how these local dynamics give rise to complex network architectures is a central question in morphogenesis. Recent advances in live imaging have made it possible to observe the growth and remodeling of branching networks with increasing spatial and temporal resolution [3–9]. However, extracting quantitative information from these data requires not only reconstructing network architecture at successive time points, but also tracking individual branches, identifying branch remodeling events, and characterizing the local developmental history of the network.

The quantitative analysis of developing branching networks presents several methodological challenges. Reliable reconstruction of network geometry is a prerequisite for such analyses, yet heterogeneous fluorescence intensity and contrast along branching structures complicate the segmentation of thin or faint branches. Beyond segmentation, several challenges arise from the dynamic nature of these networks. First, continuous changes in branch geometry through elongation, retraction, and local deformation complicate the identification of individual branches across successive images. Unlike independent particles, branches are interconnected elements whose identities cannot be reliably inferred from their spatial positions alone. Second, the continuous emergence and disappearance of branches and branch segments make it difficult to identify genuine branching events and reconstruct their local developmental history. Finally, transient contacts and overlaps between branches can generate apparent connections that do not reflect the underlying network topology. Resolving these ambiguities requires information that extends beyond the spatial organization of the network at a single time point.

Existing computational approaches only partially address these challenges. Most tools developed for the reconstruction of branching networks, including neuronal arbors (TREES, SNT, Imaris Filament Tracer, neuTube, and Neurolucida [11–19]) and vascular networks [20, 21], are primarily designed for static images. Conventional image-processing approaches may require locally adjusted thresholds and hand-tuned segmentation rules to accommodate variations in signal intensity and contrast. Moreover, even when applied to time-lapse sequences, existing reconstruction methods generally reconstruct network architecture independently at each time point, without explicitly exploiting temporal information. Methods specifically developed to analyze the dynamics of filamentous structures face additional limitations. Earlier approaches to neuronal branch tracking rely on an initial reconstruction followed by semi-automatic identification or validation of branch correspondences across successive images [22]. NeuriteTracker [23] tracks entire neurite trees but does not maintain the identity of individual internal branches. In the related context of cell protrusions, FiloQuant [24] combines image segmentation with the TrackMate framework [25], relying primarily on distance-based association. More recent approaches developed for growing fungal networks exploit graph structure and topology to maintain node and branch identities over time [9, 26]. However, unlike cell protrusions anchored to a relatively stable boundary or predominantly accretive fungal networks, developing dendritic arbors undergo extensive elongation, retraction, local rearrangements, and transient self-contacts.

These limitations highlight the need for a framework that combines robust network reconstruction with the complementary use of spatial and temporal information to maintain branch identity during network remodeling, infer local developmental histories, and resolve ambiguities in network topology.

To address these methodological challenges, we use developing *Drosophila* Class I and Class IV dendritic arborization (*da*) neurons as a model system [27, 28]. The datasets are described in Supplementary Section S1, and representative recordings are shown in Movies S1 and S2. During embryogenesis, their dendrites grow within a thin layer between the epidermis and muscles, providing a largely two-dimensional system in which to investigate the dynamics of branching networks [3, 4, 29]. Each frame in the experimental recordings is a two dimensional maximum intensity projection of a three dimensional stack [8]. Dendritic arbor morphogenesis involves extensive remodeling through alternating phases of branch elongation and retraction, side branching, and contact-induced retraction [3]. In particular, transient contacts that precede retraction can introduce artefactual connections between branches, creating apparent loops in reconstructed dendritic trees, while continuous remodeling of the arbor leads to local topological rearrangements, such as junction sliding. These features make developing *da* neurons a particularly relevant model for addressing the methodological challenges associated with the reconstruction and tracking of evolving branching networks.

In principle, exhaustive tracking of all branches and their constituent segments over time could provide the information needed to reconstruct the developmental history of a branching network. In practice, the complexity of dendritic dynamics and the ambiguities inherent to image-based reconstruction make such a unified approach difficult. We therefore decompose the problem into complementary inference tasks, each exploiting different aspects of the spatial and temporal information contained in time-lapse images. While network geometry and connectivity provide constraints for maintaining branch identity over time, temporal information can be used to identify branch initiation events, reconstruct local developmental histories, and resolve ambiguities in network topology.

Based on these principles, we introduce BRANCH (Branch Reconstruction, Association, Nascence, Chronology and Hierarchy), a modular framework designed to reconstruct developing branching networks and characterize their local dynamics from two-dimensional time-lapse microscopy images. The framework consists of five complementary modules:

## I. Reconstruction – BRANCH.Seg

A supervised deep learning approach that reconstructs the geometry of branching networks from individual microscopy images, addressing segmentation difficulties associated with heterogeneous signal intensity and contrast.

## II. Association – BRANCH.Track

A structure-aware branch tracking algorithm that exploits network connectivity and branch geometry to maintain the identity of individual branch tips and bases across successive frames.

## III. Nascence – BRANCH.Bud

A deep learning approach that directly exploits local changes between consecutive images to identify branch initiation events, independently of branch tracking.

## IV. Chronology – BRANCH.Age

A deep learning approach that exploits extended temporal sequences to estimate the local age (time elapsed since appearance) and persistence (time remaining until disappearance) of individual network segments. We train BRANCH.Age on synthetic microscopy sequences generated from simulations in which the time of appearance of each branch segment is known.

## V. Hierarchy – BRANCH.Cut

A topology reconstruction algorithm that exploits local temporal stability, defined as the minimum of the available estimates of local age and local persistence, to identify false connections between branches and resolve apparent loops in reconstructed networks.

The first four modules run from a plugin for napari [10], which applies the selected stages to a time-lapse recording and saves their outputs [Fig. 1(a) and (c)].

**FIG. 1.**
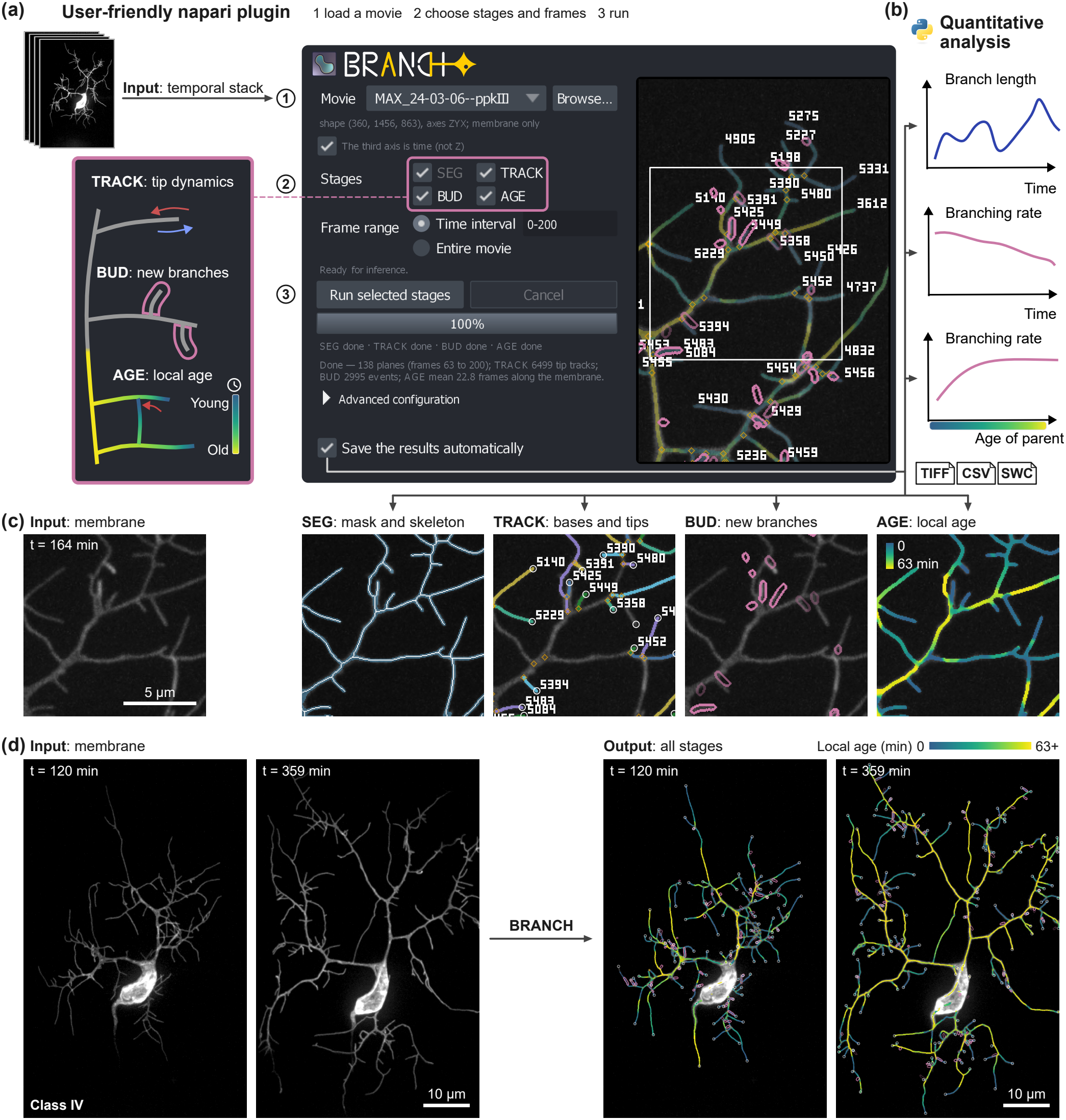
The BRANCH suite links dendritic arbor dynamics to developmental time and local branch age. (a) Workflow in the BRANCH plugin for napari [10]. A recording is loaded (1), the stages and the frames to analyze are chosen (2), and the analysis is run (3). Dark panel: the plugin after a run on a recording of a Class IV neuron (one frame per minute). (b) Quantitative analysis of the saved outputs: branch length over time (top), branching rate over developmental time (middle), and branching rate as a function of the local age of the parent segment (bottom). The curves are schematic. (c) The region outlined in (a), at the same time point, at each stage: membrane image; mask and skeleton returned by BRANCH.Seg; branch bases (orange diamonds), tips (white circles) with their track numbers, and tracked branches (segments between two branch points stay grey) obtained with BRANCH.Track; outlines of the new branches detected by BRANCH.Bud (pink); local age estimated by BRANCH.Age, defined as the time elapsed since the segment first appeared (colour scale, 0 to 63 min). Scale bar: 5 *µ*m. (d) The recording analysed in (a)–(c), the first neuron of Movies S2 and S9, at 120 and 359 min. Left: membrane image. Right: outputs of all stages (see Movie S9), with tips (white circles), branch bases (orange diamonds), new branches (pink) and local age. Scale bars: 10 *µ*m.

Using synthetic benchmarks and time-lapse imaging data of developing *Drosophila* dendritic arbors [8], we demonstrate that BRANCH outperforms existing or baseline methods in branch tracking, branch initiation detection, local age estimation, and topology reconstruction, while requiring a limited set of manually annotated images. Beyond network reconstruction and tracking, the combination of these complementary modules provides access to local developmental histories, allowing us to investigate how branch behaviors depend on both developmental time and the history of individual network segments (Fig. 1(b)). Although developed in the context of dendritic morphogenesis, the principles underlying BRANCH could be extended to a broad range of developing filamentous networks, including *C. elegans* PVD neurons [30], bacterial colonies [31], mycorrhizal [9, 32] and *Physarum* networks [33], tracheal networks [34], and oligodendrocyte arbors [35].

The diagram below distinguishes the data used to train the models from the steps used to analyze experimental movies.

**Boxes.**
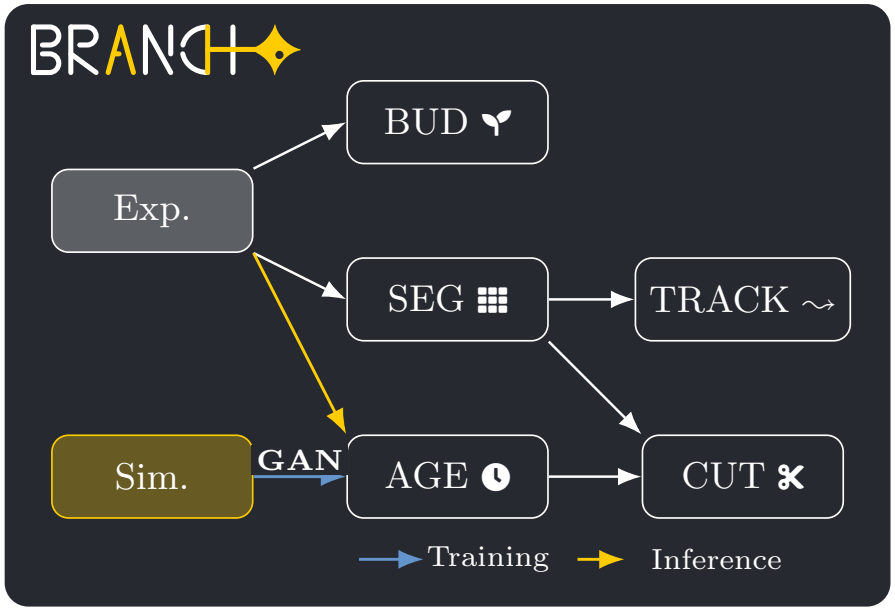
Boxes: BRANCH modules and their input data, experimental (Exp.) or simulated (Sim.). White arrows are common to training and inference; the blue arrow, through a generative adversarial network (GAN), is used for training only, and the yellow arrow for inference only.

## I. RECONSTRUCTION: BRANCH.SEG

The dendritic arbors in our *Drosophila* sensory-neuron time-lapse sequences present several challenges for segmentation. Fluorescence intensity varies strongly along the arbor, thin or faint branches may be poorly resolved, and nearby dendrites frequently touch or overlap. These effects can generate missing segments, spurious connections, and local topological ambiguities that subsequently compromise skeletonization and tracking.

BRANCH.Seg uses a two-dimensional U-Net with a ResNet backbone to predict the probability that each pixel belongs to the dendritic arbor (and a second similar U-Net for segmenting the soma of the neuron). Because dendritic pixels occupy only a small fraction of each image, the network is trained using the Generalized Dice loss [36], which compensates for the strong class imbalance between dendritic structures and background.

We trained the segmentation model on 130 annotated images of entire neurons from 46 movies (38 class I, 8 class IV) with sampled images well separated in time, which amounts to the order of 8000 individual branch tips (5000 class I, 3000 class IV). The soma class was trained on a separate set of 98 annotated images. At inference, the predicted probability maps are converted into binary masks and passed to the subsequent skeleton reconstruction and temporal analysis stages (Fig. 2(b)). The segmentation method and benchmark are described in Supplementary Section S2.

**FIG. 2.**
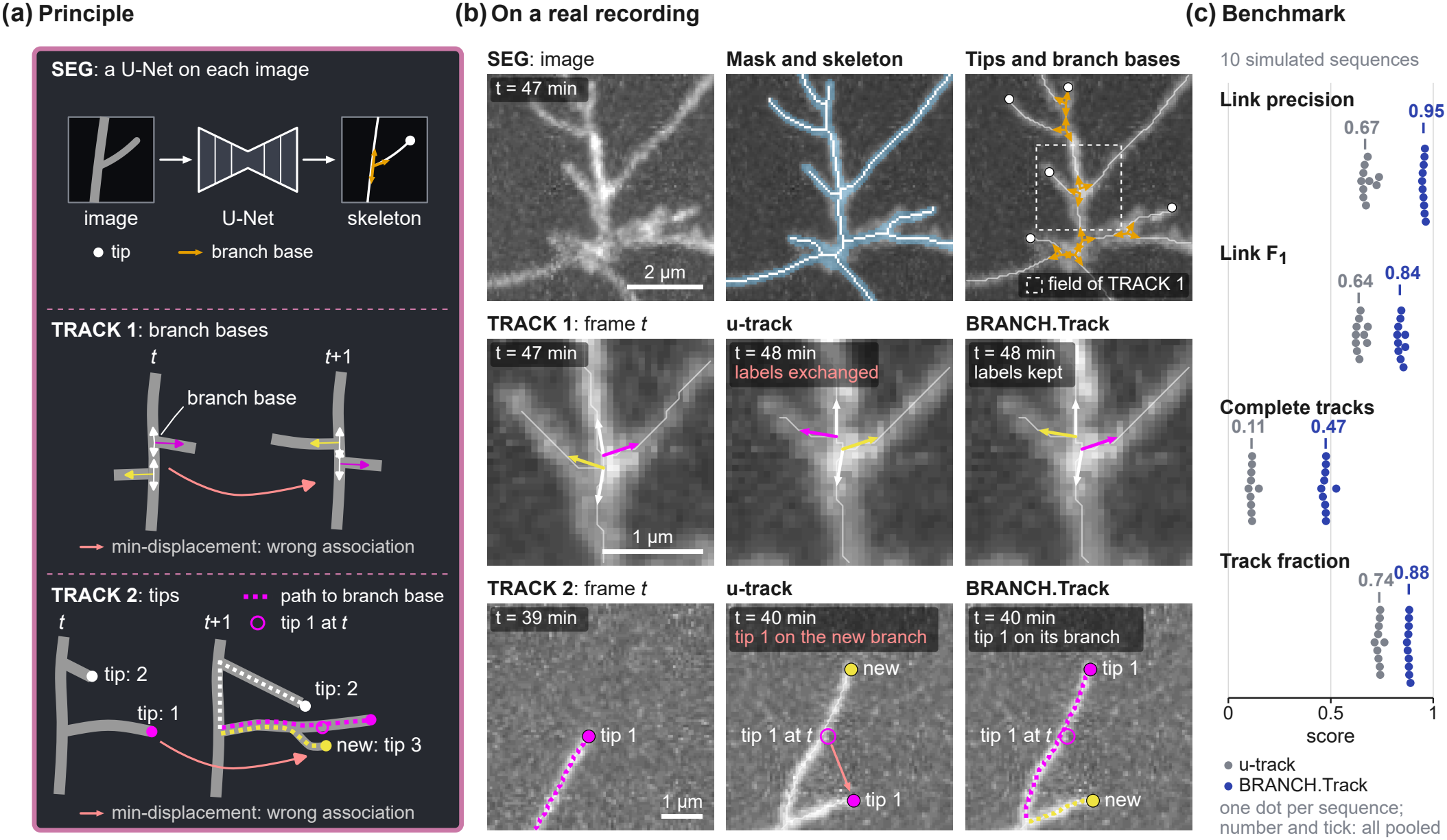
BRANCH.Seg reconstructs the arbor in each frame and BRANCH.Track follows its branch bases and tips from frame to frame. (a) Principle. SEG: a U-Net applied to each image returns the mask of the arbor; on its skeleton, the tips (dots) and the branch bases (arrows) are detected. Each branch incident to a bifurcation contributes one branch base, oriented away from the bifurcation. TRACK 1: branch bases are matched from their positions and orientations, whereas an association by minimal displacement misidentifies the two coloured branch bases. TRACK 2: the paths from candidate tips to tracked branch bases (dotted lines) are compared to compute the cost of tip association. An association by minimal displacement gives the identity of tip 1 to the new tip 3. (b) The same three steps on a recording of a Class IV neuron (one frame per minute); a colour denotes an identity. Top: membrane image, mask and skeleton, detected tips and branch bases. Middle: two bifurcations 2 pixels (0.125 *µ*m) apart exchange their order along the main branch. u-track swaps the identities of the two side branches; BRANCH.Track keeps the identity of each branch base. Bottom: a tip grows while a new branch appears. u-track gives the identity of tip 1 to the new tip; BRANCH.Track keeps it on the growing tip. The two cases were selected by eye among the pairs of frames on which the two methods disagree; recordings provide no reference tracks. (c) Benchmark on ten simulated sequences of 300 frames with known tip tracks, in which both trackers link the same tip detections: link precision, link *F*_1_ score, complete tracks and track fraction for u-track (grey) and BRANCH.Track (blue). Each dot is one sequence; the numbers and ticks give the values pooled over the ten sequences. Link recall and scores restricted to tracks of at least 20 frames are given in Supplementary Table II. Scale bars in (b): 2 *µ*m (top) and 1 *µ*m (middle and bottom).

Segmentation and topology reconstruction address different questions. The published algorithm TREES combines image reconstruction with a model of neuronal tree geometry [11]. In our pipeline, we retain apparent connections in the segmented image until temporal information can be used to interpret them. This is useful when branches touch during growth: enforcing a tree at each frame would require choosing an opening point in the cycle formed by the contact before the history of the contact is considered. BRANCH.Seg and BRANCH.Cut thus separate recovery of the visible arbor from inference of its hierarchy.

## II. ASSOCIATION: BRANCH.TRACK

Tracking the growth of a branched network differs from tracking independent particles. The identity of a branch tip is constrained not only by its position and motion, but also by its attachment to the surrounding network. BRANCH.Track exploits this additional information to track branch tips and branch bases across consecutive frames. This use of network structure allows us to track tips despite local rearrangements, such as junction sliding and transient branch contacts, as illustrated in Fig. 2(a-b).

### A. Method

*Definitions* – For each frame, we convert the skeletonized dendritic mask from BRANCH.Seg into a graph using `skan` [37] and NetworkX [38]. Nodes of degree one represent branch tips. A *bifurcation* is a junction where three or more branches meet, represented by a graph node of degree three or more. A *branch base* is the portion of an individual branch immediately adjacent to a bifurcation. A bifurcation of degree *d* therefore has *d* branch bases. Each branch base is represented by the bifurcation position and the local direction of its associated branch, oriented away from the bifurcation. Tracking branch bases individually uses both position and orientation to distinguish branches when bifurcation positions alone are ambiguous, including when nearby bifurcations temporarily merge (Fig. 2, TRACK 1).

*Branch/tip association* – BRANCH.Track proceeds in two stages; see Fig. 2, TRACK 1 and TRACK 2:

1. first, BRANCH.Track associates branch bases between consecutive frames. Spatial displacement and orientation constrain candidate associations, which BRANCH.Track selects through a minimum-cost bipartite assignment. Birth and death assignments allow branch bases to appear or disappear between frames. We solve the optimization as a minimum-cost flow problem using the NetworkX implementation of the network simplex algorithm [38, 39],
2. second, BRANCH.Track associates branch tips using the previously established branch base correspondences. For a candidate pair of tips in two consecutive frames, BRANCH.Track computes the matching cost by comparing the skeleton paths connecting each tip to compatible pairs of tracked branch bases. This step infers tip identity from the branch to which the tip belongs rather than from tip displacement alone. We compute the matching cost as follows. Let *A* and *B* denote two candidate paths between tracked branch bases and tips in two consecutive frames. Two path pixels are compatible when their distance is below a tolerance *d*_tol_ (a pixel in path A can have several compatible pixels in path B). Let *m* denote the number of pixels with at least one compatible pixel on the other path, counted in both directions, and let *u* denote the number of pixels with no compatible pixels on the other path. Path dissimilarity is defined as

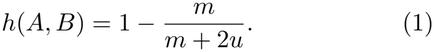

The dissimilarity is small when the paths largely overlap and approaches one as their geometries diverge. The cost of associating two tips is then the minimum path dissimilarity obtained over all pairs of tracked branch bases that are connected to the two candidate tips. A second minimum-cost assignment uses this cost to resolve tip associations, births, and deaths.

The complete cost functions, gating conditions, parameter values, and assignment formulation are provided in Supplementary Section S3.3.

### B. Results on synthetic tracking benchmarks

*Evaluation data* – Obtaining exhaustive ground-truth tracks from experimental movies would require extensive manual annotation. We therefore evaluated the tracking method using synthetic two-dimensional time-lapse sequences generated by simulations of dendritic growth. We added random global translations and local elastic deformations to reproduce the motion and deformation observed in experimental recordings (Fig. S2). To evaluate tracking independently of segmentation errors, we applied the algorithms directly to the synthetic skeletons.

*Relative performance* – We compared BRANCH.Track with u-track (version 2.3, run in two dimensions) [40, 41], a general-purpose particle-tracking framework that supports directed-motion models. We evaluated performance using link precision, link recall, and link *F*_1_ score, together with the complete-track and track-fraction measures defined in [42]. We used the u-track diffusion module for the branch bases and a persistent motion module for the tip tracking. The u-track settings, taken unchanged from its default scripts, are listed in Supplementary Section S3.

*Absolute performance* – The complete track score increases from 0.11 to 0.47, indicating improved recovery of entire reference trajectories. This score depends on both the number of reference tracks and the number of predicted tracks; it is not simply the fraction of reference tracks recovered. The track fraction increases from 0.74 to 0.88, indicating that a larger fraction of each reference trajectory is recovered within a single predicted trajectory. Track fraction measures relative temporal coverage and does not directly specify a duration in minutes.

Metric definitions, benchmark parameters, and results for long-lived tracks are reported in Supplementary Section S3.

On the synthetic benchmark, incorporating network connectivity substantially reduced spurious associations [Fig. 2(c)]. Link precision increased from 0.67 with u-track to 0.95 with BRANCH.Track, while the link *F*_1_ score increased from 0.64 to 0.84. Complete-track and track-fraction scores also increased, indicating that reducing erroneous links improved trajectory continuity. We observed the same trend when we restricted the analysis to long-lived tracks.

Figure 2(b) shows, on a recording, one case of each of the two situations sketched in Fig. 2(a). We selected these cases by eye among the pairs of frames on which u-track and BRANCH.Track disagree; they illustrate the mechanism and are not a measure of performance.

### C. Discussion

The closest precedents to our tracking of branch tips and branch bases come from the matching of anatomical trees imaged at different times [43–46]. These methods share two assumptions that fail for a developing arbor. First, they presuppose a resolved rooted hierarchy in each acquisition, whereas a dendritic skeleton contains apparent cycles created by transient contacts (Sec. V). Second, they treat topology differences between acquisitions as artefacts to be tolerated, whereas in a growing arbor the appearance, disappearance and sliding of junctions are the measured quantities.

Relative to this body of work, BRANCH.Track combines three choices. (i) The matched units are branch bases rather than bifurcation nodes or hierarchical branch labels, so that a junction can merge, split or slide between frames while its branch bases remain individually identifiable (Fig. 2, TRACK 1). (ii) Connectivity enters the tip assignment through the skeleton paths themselves, which requires neither a resolved hierarchy nor a prior global alignment. The direction of inference is thus the reverse of [47]: tip correspondence is derived from branch path correspondence, not the converse. Unlike in [48], where matched nodes constrain a spatial deformation field, matched bases determine which skeleton paths should overlap, leaving the tip at the end of each path free to move. (iii) Both stages are linear assignments with explicit birth and death arcs, with the second conditioned on the solution of the first.

Conditioning has a cost: errors in base tracking propagate to the tips anchored on them, and a tip whose path reaches no tracked base is treated as a birth or a death. The path overlap assumes deformation between frames is small relative to *d*_tol_. Finally, the benchmark isolates tracking from segmentation by operating on synthetic skeletons; on experimental data, spurious or missing skeleton segments introduce a failure mode not represented in the benchmark of Fig. 2(c).

## III. NASCENCE: BRANCH.BUD

Detecting the onset of a new branch is challenging because the earliest morphological changes are small and easily confounded with segmentation noise, local deformation of an existing dendrite, or elongation of a nearby segment. Detecting branch initiation solely from differences between consecutive segmentations is therefore unreliable.

### A. Method

BRANCH.Bud uses a U-Net with a ResNet backbone that processes pairs of consecutive images (Fig. 3(a)). This architecture has been shown to be efficient at detecting cell division in time-lapse data [49–51].

**FIG. 3.**
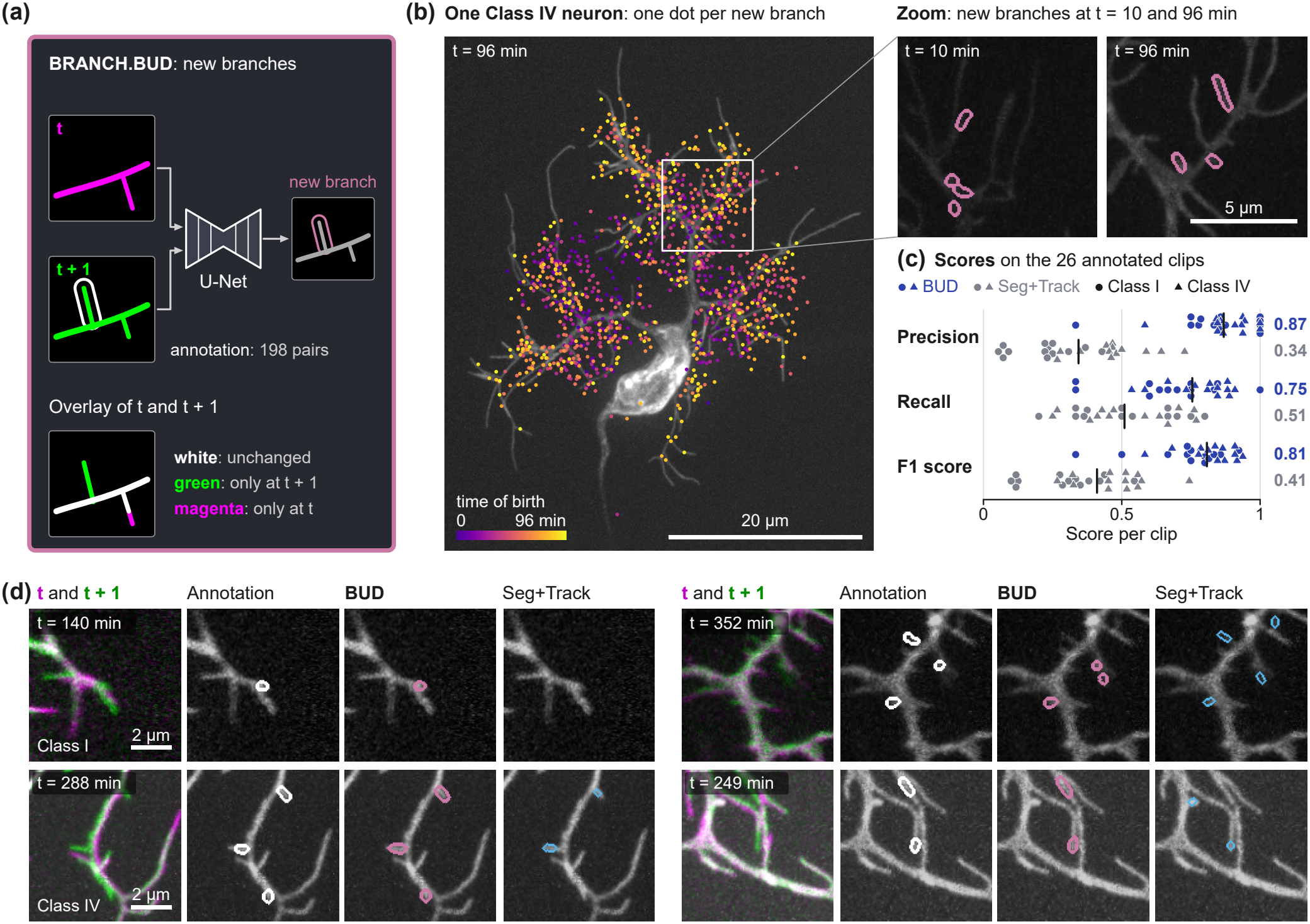
BRANCH.Bud detects branch initiation from pairs of consecutive frames. (a) Principle. Two consecutive frames, *t* (magenta) and *t* + 1 (green), are supplied to a U-Net, which detects new branches (pink outline). The white contour is a human annotation; the network was trained on 198 annotated frame pairs (Supplementary Section S1). In the overlay, structures present in both frames appear white. (b) Application to a recording of a Class IV neuron (one frame per minute). Left: last frame of a 96 min sequence; each dot marks one branch initiation event, coloured by its time of birth. Right: enlarged views of the boxed region at *t* = 10 min and *t* = 96 min, with outlines of the branches detected at that time. (c) Precision, recall, and *F*_1_ score on 26 annotated validation clips for BRANCH.Bud (blue) and the baseline (Seg+Track, grey), which infers births from new tip tracks. Each marker is one clip (circles: 13 Class I clips; triangles: 13 Class IV clips); ticks and numbers give the scores obtained when the events of all clips are pooled. See Supplementary Section S4 for metric definitions and event matching criteria. (d) Examples from these clips for Class I (top) and Class IV (bottom) neurons. Each example shows the overlay of frames *t* and *t* + 1, followed by frame *t* + 1 with outlines of the annotated branch births (white), BRANCH.Bud detections (pink), and Seg+Track detections (light blue). BRANCH.Bud recovers every annotated birth in three of the examples; in the upper right example, it misses one birth and returns one false detection. Scale bars: 20 *µ*m and 5 *µ*m in (b); 2 *µ*m in (d).

We train the network on manually annotated branch-initiation events. At inference, we treat each spatially distinct region in the predicted mask as a candidate branch-initiation event.

We describe the network architecture, temporal input construction, annotation procedures, training parameters, and event-matching criteria in Supplementary Section S4.

### B. Results

We compare BRANCH.Bud with a baseline that infers branch initiation from newly appearing tracks generated by BRANCH.Seg and BRANCH.Track. This baseline is sensitive to segmentation fluctuations and tracking errors, with many short, spurious segments detected as branch births. In contrast, BRANCH.Bud directly identifies the spatiotemporal signature of branch birth from unprocessed acquisitions.

BRANCH.Bud achieved a precision of 0.87 and a recall of 0.75, substantially reducing both false detections and missed branch-initiation events relative to the tracking-based baseline (Fig. 3(c)). Qualitative examples show that the model detects short nascent branches while avoiding many apparent births caused by displacement or local rearrangement of existing dendrites (Fig. 3(d)).

### C. Discussion

BRANCH.Bud separates the detection of branch initiation from the reconstruction of branch trajectories. These tasks do not systematically fail in the same way: a branch can be visibly emerging even when its subsequent tip track is fragmented, while the start of a track does not always correspond to a biological birth. The improvement over detections inferred from BRANCH.Seg and BRANCH.Track supports this separation. The approach follows the broader idea of identifying a biological event from local changes in the images, as in the detection of cell divisions from successive images [51], here applied to the appearance of a new dendritic branch.

This separation is useful for studying how branching contributes to arbor development. Branch counts in individual frames reflect both the appearance and disappearance of branches, whereas detected initiation events provide a direct measure of their appearance. Combining BRANCH.Bud with BRANCH.Track can distinguish initiation from subsequent branch survival; combining it with BRANCH.Age can relate initiation to the age of the parent segment. Such analyses could help distinguish changes in branch production from changes in branch maintenance.

## IV. CHRONOLOGY: BRANCH.AGE

*Objective* – The local age of a dendritic segment is the time elapsed since that segment first appeared. For a point *P* on the arbor observed at time *t*, let *t*_birth_(*P*) denote the first time at which the corresponding local segment was present. The age of the branch element *P* at the current time *t* is given by

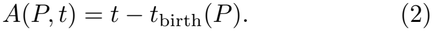

This segment age differs from the uninterrupted occupancy time at a fixed pixel, which can reset when a branch moves or temporarily disappears from the segmentation.

*Estimation challenge* – Estimating local branch age from time-lapse images is difficult because dendrites undergo local displacement, elastic deformation, elongation, and retraction. Consequently, the history of a segment cannot be recovered reliably by comparing the occupancy of fixed pixel coordinates across frames.

### A. Method

*Architecture* – BRANCH.Age takes a sequence of consecutive frames (here *N* = 64) as input to a two-dimensional U-Net with a ResNet encoder (Fig. 4(a)); time is represented along the input-channel dimension. The pixelwise regression yields the age map for the arbor within the final frame of the input sequence (Fig. 4(b)). Applying the trained estimator to the time-reversed movie gives local persistence, the time remaining until a segment disappears. We compute the regression loss and evaluate predictions on pixels belonging to the dendritic mask provided by BRANCH.Seg, as the age is undefined outside the arbor; see Movie S8.

**FIG. 4.**
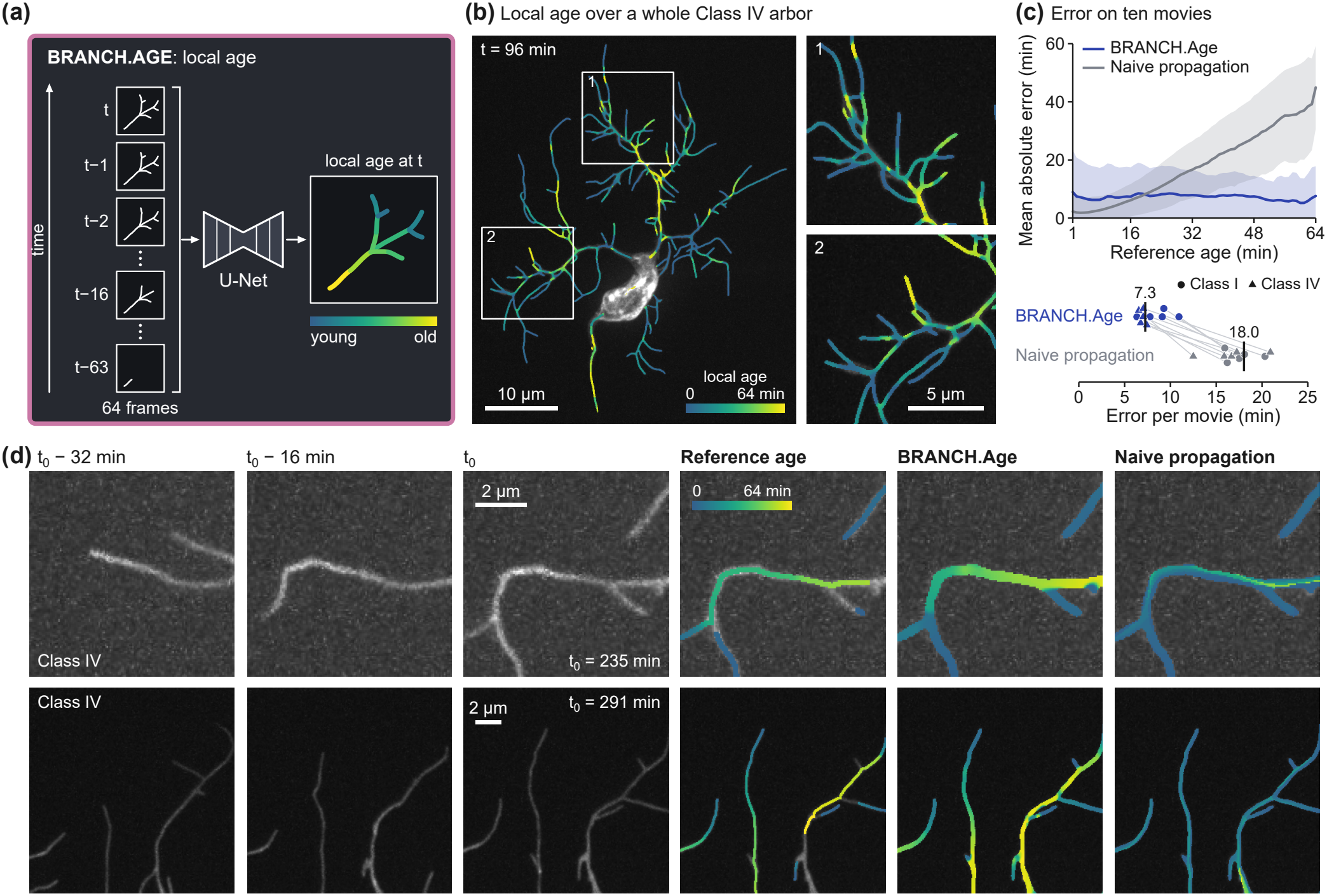
BRANCH.Age estimates the local age of dendritic segments from a stack of consecutive frames. (a) Principle. The 64 most recent frames of a recording, from *t−* 63 to *t*, are supplied to a U-Net as input channels; the network returns the local age of every point of the arbor in frame *t*. (b) Local age estimated by BRANCH.Age at *t* = 96 min on a Class IV neuron (one frame per minute), with enlarged views of the boxed regions. (c) Error on ten experimental sequences (Supplementary Section S1) for BRANCH.Age (blue) and naive propagation (grey). Top: mean absolute error for each reference age from 1 to 64 min (reference ages above 64 min are clipped to 64 min), pooled over the labelled pixels of the ten sequences; shaded bands show one standard deviation. Bottom: error of each sequence, averaged with equal weight over the reference ages (circles, Class I; triangles, Class IV; lines connect values for the same sequence). The vertical marks give the averages of the two curves over the 64 reference ages, 7.3 and 18.0 min. (d) Two examples from Class IV recordings; the bottom row is taken from the neuron of (b). Each row shows the membrane at *t*_0_ *−*32 min, *t*_0_ *−*16 min and *t*_0_, followed by the reference local age derived from BRANCH.Track trajectories, available only along tracked branches (lines widened for display), and the local ages estimated by BRANCH.Age and naive propagation on the membrane mask. Mean absolute error over the labelled pixels: 4.8 against 14.5 min (top); 6.1 against 20.2 min (bottom). The colour scale in (b) and (d) runs from 0 to 64 min. Scale bars: 10 *µ*m and 5 *µ*m in (b); 2 *µ*m in (d).

*Training loss* – Training minimizes a weighted squared error between predicted and reference ages, using only pixels with positive reference age. Each selected pixel receives a weight inversely proportional to the number of selected pixels with the same reference age in the current batch. The weights are normalized by their sum over selected pixels. Apart from small numerical stabilization terms, this gives equal total weight to each age category present in the batch. Evaluation instead uses the mean absolute error averaged equally over reference ages from 1 to 64 frames (Supplementary Section S5).

*Training data* – We generated 165 synthetic growing arbors (132 for training and 33 held out for testing) for which the birth time of every segment is known exactly. We used an image-to-image translation model to convert the simulated masks into microscopy-like images, producing synthetic temporal sequences together with exact pixel-level age maps [52]. We trained BRANCH.Age on these synthetic image-age pairs. Such synthetic training solves the problem of obtaining direct experimental annotations of local age, which are both sparse and biased toward branches that can be followed reliably over an extended duration (typically exceeding 50 frames).

Architectural details and the complete metric definition are reported in Supplementary Section S5.

### B. Results

*Evaluation data* – We first evaluate BRANCH.Age on synthetic test sets (generated through a procedure similar to that used for the training set); BRANCH.Age is then tested on ten experimental image sequences (five Class I and five Class IV neurons), using a selected set of long-lived branch trajectories produced by BRANCH.Track (Supplementary Section S5.1.b).

*Relative performance* – BRANCH.Age outperforms the *naive propagation* baseline, in which the age is estimated from the most recent appearance of each pixel in a sequence of binary segmentation masks; see Fig. 4(c) and Supplementary Section S5. The largest gains of BRANCH.Age occur for older segments, on both the experimental and simulated datasets. We attribute BRANCH.Age’s performance to its explicit use of temporal image information: rather than relying on fixed pixel identities, it can accommodate branch motion and deformation and is therefore less sensitive to transient segmentation errors. Figure 4(c) shows the error of both methods as a function of the reference age on the experimental data: that of naive propagation increases steadily with age, from about two frames for the youngest segments to about 45 frames at an age of 64 frames, whereas that of BRANCH.Age remains between 5 and 9 frames over the whole range. Two examples are shown in Fig. 4(d).

*Absolute performance* – BRANCH.Age yields a weighted mean absolute error (WMAE) of 9.3 frames on synthetic data and 7.3 frames on experimental data, compared with 25.0 and 18.0 frames for naive propagation. The metric computes the mean absolute error separately for each reference age from 1 to 64 frames, then averages these 64 errors with equal weight. This prevents ages represented by more pixels from dominating the evaluation (Supplementary Eq. S5.3).

### C. Discussion

BRANCH.Age estimates local branch age without reconstructing a complete trajectory for every segment. Simulated arbors provide dense reference ages that are difficult to annotate experimentally, while image translation [52] supplies the microscopy appearance used for training. Related strategies use synthetic vessel networks to train segmentation of photoacoustic images [21], or simulated microscopy images for emitter localization and uncertainty estimation [53]. Beyond age prediction, synthetic training offers a way to infer quantities that are difficult to annotate directly in experimental images, provided that the simulations reproduce the relevant dynamics and image formation.

Studies of dendritic morphogenesis emphasize the contribution of branch initiation to arbor development [3, 8]. Coupled with BRANCH.Bud, BRANCH.Age enables us to quantify branching dynamics by relating the number of new branches per unit length of parent branch to the local age of the parent segment, while accounting for the developmental time of the neuron.

## V. HIERARCHY: BRANCH.CUT

During dendritic arbor development, branches frequently come into contact before retracting. Although the underlying arbor has a tree topology, segmentation can merge touching branches and introduce apparent cycles in the reconstructed skeleton. These cycles prevent an unambiguous assignment of parent and child relationships.

### A. Method

BRANCH.Cut resolves these ambiguities using temporal information from BRANCH.Age. Local age is the time elapsed since a segment appeared, and local persistence is the time remaining until it disappears. BRANCH.Age estimates these quantities by processing the movie in the forward and reversed directions, respectively. At each point, temporal stability is the minimum of the available estimates of local age and local persistence. Transient contacts are expected to have lower temporal stability than established dendritic segments (Fig. 5(a)).

**FIG. 5.**
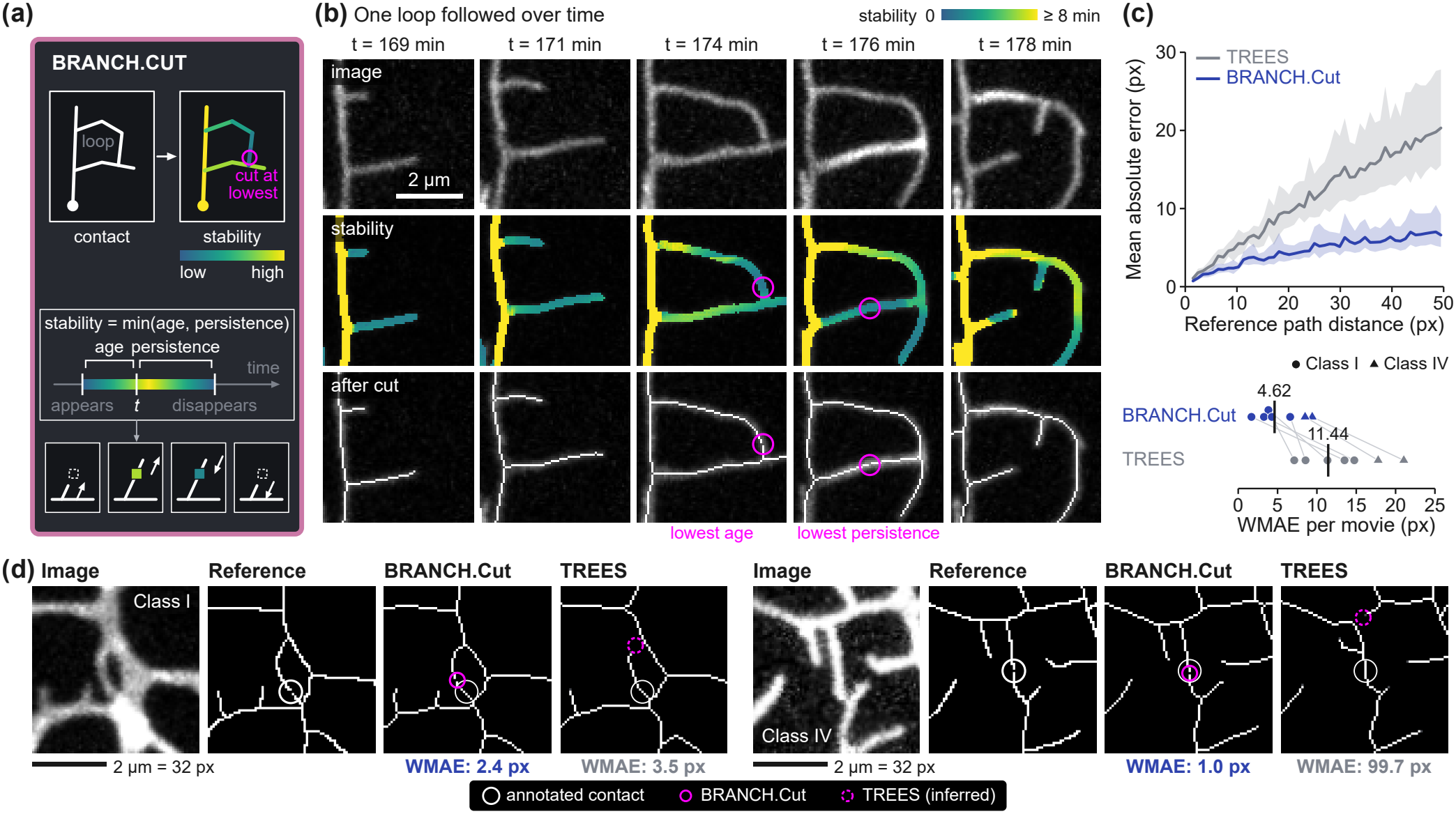
BRANCH.Cut opens apparent loops using temporal stability. (a) BRANCH.Cut opens a loop formed by branch contact at the point of lowest temporal stability, defined as the minimum of local age and local persistence. (b) Loop opening in the Class IV recording in Fig. 1. Rows show the image, temporal stability (scale from 0 to 8 min), and skeleton after BRANCH.Cut. Open circles mark the cut, which shifts from the point of lowest age at 174 min to a segment of lowest persistence at 176 min. Scale bar, 2 *µ*m. (c) Benchmark on 19 annotated frames from seven recordings (Supplementary Section S1). The top panel shows the mean absolute path length error for reference distances up to 50 pixels, grouped into 50 bins. Bands show 95% intervals from resampling recordings. The bottom panel shows weighted mean absolute error (WMAE, Supplementary Eq. (S6.6)) by recording, with circles for Class I and triangles for Class IV. Vertical marks show pooled WMAE values of 4.62 pixels for BRANCH.Cut (blue) and 11.44 pixels for TREES [11] (grey). (d) Two benchmark regions. Open circles mark the annotated contact (white), the BRANCH.Cut opening (magenta), and the inferred TREES opening (dashed, Supplementary Section S6). Values give the WMAE within each region. Scale bars, 2 *µ*m. In (c) and (d), BRANCH.Cut uses age maps from the released BRANCH.Age model.

BRANCH.Cut computes a minimum cycle basis of the current skeleton graph using NetworkX [38, 54]. Candidate cut points lie on skeleton edges between graph vertices. BRANCH.Cut selects the candidate cut point with the lowest cut score across eligible cycles in the basis, opens the corresponding cycle, and recomputes the basis. Once no eligible cycle remains, or the remaining ones cannot be opened without ambiguity based on temporal information, the same process of iterative cycle opening is repeated with another cut score. This second score is defined as the number of shortest paths between branch tips that use the edge associated with the candidate cut point. Further implementation details are provided in Supplementary Section S6.

### B. Results

We evaluated BRANCH.Cut on 19 annotated frames from seven experimental recordings (Supplementary Section S1). We quantified local topological error by comparing shortest path distances between corresponding points in the predicted and reference skeletons. The weighted mean absolute error (WMAE), defined in Supplementary Eq. (S6.6), was 11.44 pixels for TREES and 4.62 pixels for BRANCH.Cut (Fig. 5(c)). Figure 5(b) follows one loop over time: the cut lies first at the youngest point of the loop, then on the part of the loop that leaves the segmentation next. Figure 5(d) shows two regions of the annotated frames.

### C. Discussion

BRANCH.Cut uses temporal information to resolve apparent contacts, improving on the TREES baseline that reconstructs a tree from each frame independently [11].

A first limitation arises when a persistent contact has temporal stability comparable to that of dendritic segments. If the cycle remains after the temporal stability passes, BRANCH.Cut uses network geometry to select a cut, and the correct cut point can remain ambiguous.

A second limitation occurs during transient overlaps. When a branch tip extends beyond another branch, cutting at the initial contact point can disconnect the protruding segment and make it appear as a separate branch. A possible extension of the present work would combine temporal stability with branch orientation and continuity across frames, and use branch tracking to preserve the identity of protruding segments during transient overlaps.

## DISCUSSION

Our results demonstrate that reconstructing dendritic dynamics requires more than tracking changes in arbor geometry across successive images. Branch identity, initiation, age, and hierarchy present distinct inference problems that cannot always be resolved from the same information. BRANCH addresses these problems by exploiting network connectivity to track branches, temporal changes in image intensity to detect branch initiation and estimate local branch age, and temporal stability to resolve topological ambiguities. The central contribution of this framework is thus not only improved reconstruction accuracy, but the ability to extract different aspects of branch history despite the ambiguities introduced by growth, retraction, and transient contacts [3, 4].

These measurements provide new opportunities to investigate how local dendritic dynamics determine global arbor architecture. In particular, combining branch initiation events with local branch age and subsequent branch trajectories could help distinguish the contributions of branch production and maintenance to dendritic growth.

Such measurements could reveal whether the probability of branch initiation depends on the local age of the parent segment after accounting for the developmental time of the neuron, and whether these relationships differ between neuronal classes or experimental conditions. This would extend existing studies of dendritic morphogenesis [3–5, 7, 8] by connecting local branch histories to the emergence of arbor morphology.

BRANCH.Track was evaluated independently of BRANCH.Seg, using synthetic skeletons. We therefore did not quantify how segmentation errors propagate to branch tracking and affect the biological measurements obtained from the complete pipeline. Such an evaluation would require human annotators to track branch tips and branch bases across successive frames of experimental recordings. Producing these reference trajectories would require substantial manual effort.

A natural extension would be to match entire branching networks across successive frames rather than sequentially matching branch bases and branch tips in BRANCH.Track. Joint inference of branch base and tip correspondences could allow network geometry and topology to constrain both assignments, building on existing graph matching and network reconstruction formulations [48, 55]. Extending this approach across multiple frames and incorporating information on branch initiation and local branch age could further improve the spatiotemporal reconstruction of branching networks. Beyond improving reconstruction accuracy, this could enable more complete estimates of branch lifetimes, branching rates, and their dependence on local developmental history.

Although developed for dendritic arbors, the general strategy of combining structural and temporal information could also be extended to other evolving filamentous networks, such as the arbors of *C. elegans* PVD neurons [30], fungal [9, 26, 32] or tracheal [34] networks, provided their specific growth dynamics and topological constraints are taken into account. For instance, branch fusion in fungal networks generates genuine loops, which should be distinguished from apparent loops resulting from branch contacts or overlaps. Adapting BRANCH to these systems would require annotated images for segmentation and branch initiation detection, simulations reproducing the relevant growth dynamics for local age estimation, and adaptation of the tracking parameters and topological constraints. An extension to 3D would additionally require volumetric image sequences and annotations, together with adaptation of the segmentation, skeletonization, and temporal inference methods. Such extensions would allow us to investigate whether the relationships between local branch dynamics, local branch age, and global network architecture are shared across biological systems and would represent an interesting avenue for future research.

## Contributions

T.L. and J-F. R. supervised the work. M.-E. P. designed the tracking and image analysis pipelines, the annotation, simulations, GAN-based synthetic data generation, benchmarking approach. Y. P. contributed to the annotation of new branch detection data, generation of synthetic data, benchmarking and figures. C. B. and M. C. acquired experimental data. M.-E.P. and J.-F.R. wrote the manuscript with input from all authors.

## Acknowledgments

We thank Christopher Mazzerbo for his contribution to the BUD pipeline and his feedback on using it. This work was supported by the ANR Dendromorph project (AAP2022), awarded to T. L. and J-F. R. It also received funding from France 2030, the French Government program managed by the French National Research Agency (ANR-16-CONV-0001), and from the Excellence Initiative of Aix-Marseille University (A*MIDEX) through CENTURI. M.-E. P. and Y. P. were supported by CENTURI PhD fellowships, and M.-E. P. was further supported by an ATER fellowship from the Collège de France. M. C. was supported by a long term EMBO fellowship (ALTF 62-2020), followed by support from CENTURI and ANR Dendromorph. C. B. and J-F. R. are supported by CNRS, and T. L. is supported by the Collège de France.

## Data availability

Data are available on Zenodo, BRANCH deposit (models, retraining data, tracking benchmark and supplementary movies [56]) and our code is available on GitHub, BRANCH code repository [57].

## Movie descriptions

Movies S1–S9 are part of the Zenodo deposit [56]. Each movie shows two neurons one after the other; frames are one minute apart and are played at 8 frames per second.

- **Movie S1 – Class I dendritic arbor dynamics**. Representative time-lapse movies of two developing Class I sensory neurons.
- **Movie S2 – Class IV dendritic arbor dynamics**. Representative time-lapse movies of two developing Class IV sensory neurons.
- **Movie S3 – Segmentation and tracking of a Class I neuron**. Two representative Class I neurons. Each branch segmented by BRANCH.Seg and tracked by BRANCH.Track keeps its own colour and its numerical identifier, written at its tip, throughout the movie; orange diamonds mark the branch bases.
- **Movie S4 – Segmentation and tracking of a Class IV neuron**. Two representative Class IV neurons, shown as in Movie S3: each tracked branch in its own colour with its numerical identifier at its tip, and the branch bases as orange diamonds.
- **Movie S5 – Detection of nascent side branches in a Class I neuron**. Two representative Class I neurons showing nascent side-branch formation and the corresponding detections produced by BRANCH.Bud (magenta outlines, displayed for five frames, opaque for three and fading over the next two).
- **Movie S6 – Detection of nascent side branches in a Class IV neuron**. Two representative Class IV neurons, shown as in Movie S5.
- **Movie S7 – Local branch-age estimation in a Class I neuron**. Local branch age estimated by BRANCH.Age along two developing Class I dendritic arbors, in the viridis colour scale, semitransparent over the membrane mask. Each neuron’s movie starts at its 64th frame, the first preceded by the 63 frames the estimate requires.
- **Movie S8 – Local branch-age estimation in a Class IV neuron**. Local branch age along two developing Class IV dendritic arbors, shown as in Movie S7.
- **Movie S9 – Class IV overall dynamics**. Movies of two Class IV neurons with overlays showing branch base and tip tracking (with associated numerical IDs), detected new branches (displayed for five frames, opaque for three and fading over the next two), and age evolution (local branch age in the viridis colour scale, semi-transparent over the membrane mask). Each neuron’s movie starts at its 64th frame, as in Movies S7 and S8.

## Use of AI tools

We used Claude and ChatGPT to proofread the manuscript and Claude Code to help package the code as a napari plugin. We then manually checked all text and code.

## Supplementary information

### Section S1: Datasets and benchmarks

#### 1. Experimental movies

All experimental data are time-lapse recordings of the dendritic arbor of single *Drosophila* embryonic sensory neurons of Class I and Class IV, stored as 8-bit stacks of the registered membrane-fluorescence channel. Recordings acquired every 30 s were decimated to one frame per 60 s, and every stack used for analysis was registered with the ImageJ SIFT plug-in, so that the nominal frame interval is 60 s (the intervals carried by the TIFF headers lie between 59.86 and 60.13 s). Of the 31 time-lapse stacks available, 21 contribute to at least one data set: 12 Class I stacks totalling 3,906 frames (74 to 661 frames each, 494 *×* 288 to 1007*×* 461 pixels), 5 Class IV stacks totalling 1,934 frames (311 to 481 frames each, up to 1464 *×*956 pixels) and 4 Class IV stacks recorded under microtubule inhibitors (2,164 frames), which were used only to annotate somata. TIFF headers give a pixel size of 0.0625 *µ*m for four stacks and 0.0769 *µ*m for two stacks. The supplementary movies show three recordings from each class. The training datasets also include annotated frames from 56 earlier acquisitions. The membrane fluorescence recordings of Class I and Class IV neurons were acquired at 21 to 22 ^*°*^C on an inverted Nikon Eclipse Ti microscope equipped with a Yokogawa CSU-X1 spinning disk confocal unit and a Nikon Plan Apo oil immersion objective (100*×*, numerical aperture 1.45). Fluorescence was excited at 491 nm. Optical sections were spaced 1 *µ*m apart for Class I neurons and 0.5 *µ*m apart for Class IV neurons. Each two dimensional frame was obtained by maximum intensity projection of the corresponding stack [8].

#### 2. Annotated data sets and training sets

The skeleton-segmentation model BRANCH.Seg was trained on the skeleton set: 131 images with 130 arbor-trace masks (469 connected components, approximately 2.90*×* 10^6^ annotated pixels), of which 11 images come from these stacks (8 from 880, 3 from CIV1115) and 120 from the earlier acquisitions. Skeletonized to a width of one pixel, these masks hold approximately 5.06 *×*10^5^ skeleton pixels. The soma model was trained on 98 soma masks (approximately 5.93 *×*10^5^ pixels, 87 components; 82 of the 98 masks contain the soma label), 20 of them from these stacks (880 and MT1 to MT4). A further set of 147 arbor masks (3,754 components, approximately 4.61 *×*10^6^ pixels) is provided for retraining and was not used for the models reported here. The nascent-branch training set holds 198 annotated frame pairs (13 of them time-reversed copies; 1,163 annotated components, approximately 4.11 *×*10^4^ pixels; 181 positive and 17 empty masks), 76 pairs from these stacks and 122 from the earlier acquisitions. The BRANCH.Age dataset comprises 165 synthetic 64-frame stacks with dense age maps (132 for training, 33 held out; approximately 1.85 *×*10^6^ labelled pixels across both sets, approximately 1.46 *×*10^6^ of them in the training split), generated from 100 simulated arbors and painted in the style of the experimental images. The four models reported here were trained with a crop size of 256 pixels, a batch of 5 (1 for BRANCH.Age) and a learning rate of 10^*−*4^, and each is released as a single set of trained weights. The soma, Bud and Age models were trained for 20,000, 40,000 and 100,000 optimisation steps.

#### 3. Benchmark data sets

Segmentation is evaluated on 19 annotated frames taken from 7 recordings (15 Class I, 4 Class IV) with 1,000 probe points each (Table I). Tracking is evaluated on the synthetic corpus of 10 simulated sequences of 300 frames of 1600 *×*1600 pixels, which contain 27,828 ground-truth tip tracks (1,675 of them of at least 20 frames), 146,380 tip detections and 118,552 links (Table II and Fig. 2(c) of the main text). Nascent-branch detection is evaluated on 26 real clips of 11 frames taken from 6 recordings (13 Class I and 13 Class IV clips) whose middle-frame masks carry 306 annotated branch-initiation events (81 and 225 for the two classes; approximately 1.46 *×*10^4^ pixels; Fig. 3(c) of the main text); 7 of the 26 clips come from recordings that also contributed training frames. Age estimation is evaluated on the 10 real movies CI23, CI24, CI24b, CI1207a, CI1207b, CIV1019, CIV1115, CIV02, CIV06 and CIV22 (4,580 frames, 3,950 of them evaluated, approximately 3.77 *×* 10^6^ labelled pixels), whose sparse age labels are derived from BRANCH.Track trajectories rather than from independent annotation (Fig. 4(c) of the main text and Table III), and on the 33 held-out synthetic stacks (approximately 3.89 *×*10^5^ labelled pixels). Loop opening uses the same 19 frames as the segmentation benchmark (Sec. S6).

**TABLE I.**
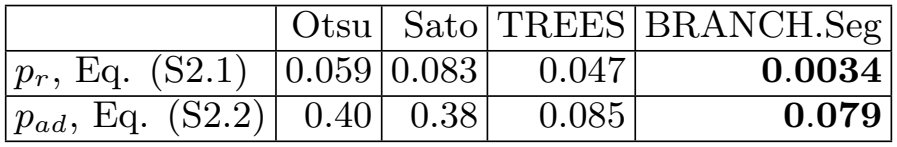
Comparison of segmentation results. Values on the 19-image test set, 1000 probe points per image. *p*_*r*_ (Eq. S2.1) is the probability that a reference skeleton pixel lies more than 5 pixels away from the predicted mask, i.e. the fraction of the reference structure that the method misses; *p*_*ad*_ (Eq. S2.2) is the probability that two reference pixels connected along the reference skeleton are not connected in the predicted mask (a rejected pixel counts as disconnected), i.e. the fraction of the reference connectivity that the method breaks. Both are error rates: the lower, the better, and 0 would mean that every reference pixel is recovered within tolerance and every connection is preserved. Best values in bold.

|  | Otsu | Sato | TREES | BRANCH.Seg |
|---|---|---|---|---|
| *p<sub>r</sub>*, Eq. (S2.1) | 0.059 | 0.083 | 0.047 | **0.0034** |
| *p<sub>ad</sub>*, Eq. (S2.2) | 0.40 | 0.38 | 0.085 | **0.079** |

**TABLE II.** Benchmarking u-track [40, 41] against BRANCH.Track. Benchmark t1-20250921: ten simulated sequences of 300 frames, identical tip detections for both trackers, metrics computed on the counts pooled over the ten sequences.

| Metric | Definition | u-track [40, 41] | BRANCH.Track |
|---|---|---|---|
| Link Precision | Eq. (S3.1) | 0.67 | **0.95** |
| Link Recall | Eq. (S3.2) | 0.61 | **0.75** |
| Link F1 score | Eq. (S3.3) | 0.64 | **0.84** |
| CT | Eq. (S3.4) [42] | 0.11 | **0.47** |
| TF | Eq. (S3.7) [42] | 0.74 | **0.88** |
| CT min20 | Eq. (S3.4) [42] | 0 | **0.057** |
| TF min20 | Eq. (S3.7) [42] | 0.34 | **0.51** |

**TABLE III.** BRANCH.Age performance. Evaluation WMAE in frames on synthetic and experimental test data, defined as the mean absolute error averaged equally over reference ages from 1 to 64 frames (Eq. S5.3). Lower values indicate more accurate age estimates.

|  | Synthetic | Experimental |
|---|---|---|
| BRANCH.Age | 9.3 | 7.3 |
| Naive propagation | 25 | 18 |

### Section S2: BRANCH.Seg

Signal intensity often varies along dendrites, so faint neurites are prone to missing segments or disconnections in the reconstructed tree. Limited spatial resolution can also make neurite boundaries difficult to delineate; when two branches come into contact, their relative hierarchy may become ambiguous. A traditional reconstruction strategy proceeds in two steps: branch points are first identified from the segmented neuronal voxels, after which a voxel-scooping procedure traces the arbor outward from the soma to reconstruct the dendritic tree.

#### 1. Dataset and evaluation metric

##### Dataset

We considered 19 images from 7 time-lapse recordings (Sec. S1).

##### Metrics

Classical segmentation metrics that compare the shapes of objects with nonzero area are not precise enough to assess the topology of a linear structure. For example, the Jaccard index (for two finite sets *A* and *B*, their Jaccard index *J* (*A, B*) is the cardinality of their intersection divided by the cardinality of their union: *J* (*A, B*) = |*A ∩ B* | */* |*A ∪B* |) on the pixel sets would be too unforgiving: a one-pixel offset in the predicted mask would lead to a very small intersection with the ground truth, even if the network topology is unchanged. A permissive Jaccard index in which pixels are accepted if they are close enough to the ground truth would give a better estimate of segmentation quality, but it would fail to account for disconnections in the mask: a missing pixel in the middle of a branch would not penalize the metric while radically changing the topology of the object.

To better reflect the intended use of the reconstructed structure, we propose two alternatives to the Jaccard index:

1. the probability of rejection (denoted *p*_*r*_): given a pixel in the ground truth mask, what is the probability that it is more than 5 pixels away from the predicted mask? Formally,

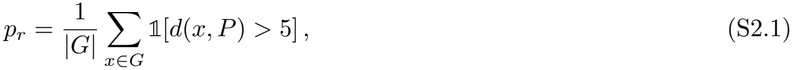

where *G ⊂* ℤ ^2^ denotes the set of pixel coordinates belonging to the ground-truth mask, *P ⊂* ℤ ^2^ the set of pixel coordinates belonging to the predicted mask, *d*(*x, P*) = min_*y∈P*_ *∥x −y∥* the Euclidean distance from pixel *x* to the predicted mask, and 1[*·*] the indicator function; Eq. (S2.1) represents the fraction of ground-truth probe pixels whose distance to the predicted mask exceeds 5 pixels.
2. the probability of disconnection including rejection (denoted *p*_*ad*_); for every pair of pixels in the ground truth mask that are connected through a path in the mask, what is the probability that they are not connected in the predicted mask (if one pixel of the pair is not included in the predicted mask, the pair is considered disconnected)? More formally, let 𝒫 denote the set of unordered pairs (*x, y*) *∈G ×G* that are connected by a path in the ground-truth mask. The all-pairs disconnection probability *p*_*ad*_ is defined as

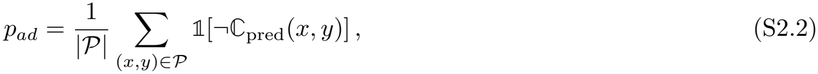

where ℂ _pred_(*x, y*) = 1 if a connecting path exists between *x* and *y* in the predicted mask, and 0 otherwise. Pairs for which at least one pixel is rejected are counted as disconnected.

##### Statistics

For each image in the test set, we randomly sample 1000 probe points from the ground truth and project them onto the predicted mask for each method.

### 2. Method

#### a. Benchmarking methods: TREES, Otsu, Sato

##### TREES toolbox [11]

To ensure that reconstructed neuronal morphologies remain acyclic, the TREES Toolbox uses a greedy minimum-spanning-tree (MST)-like procedure operating on skeletonized carrier points. During the MST-tree routine, each unconnected carrier point is iteratively attached to the growing tree according to a composite cost that combines the Euclidean distance to a candidate parent node (the “wiring” cost) with the path length from that node to the root (the “conduction-time” cost). The balancing factor (bf) controls the relative contributions of these costs, setting the trade-off between minimizing total wiring and minimizing path length to the soma. Low values of (bf) favor short local connections, whereas higher values increasingly favor reduced path length to the root, thereby promoting longer primary cables with more distal branching. Because each carrier point is connected only once and previously established connections are not rewired, the procedure produces a connected spanning tree without cycles, consistent with the tree-like topology of neuronal arbors [11].

##### Otsu-based thresholding followed by skeletonization

As the simplest baseline, the image is binarized using Otsu’s global thresholding method, which selects a single intensity threshold by maximizing inter-class variance. The resulting binary mask is then skeletonized to extract a one-pixel-wide representation of the segmented structure. This approach is computationally inexpensive but sensitive to intensity inhomogeneities and noise, and does not explicitly account for the elongated geometry of neurite-like structures.

##### Hysteresis thresholding [58] on Sato vesselness [59]

As a more geometry-aware baseline, we apply the Sato vesselness filter, which enhances line-like and tubular structures based on the eigenvalues of the Hessian matrix. The vesselness response is then binarized using hysteresis thresholding, with a high threshold to identify confident vessel pixels and a lower threshold to include weaker responses that are connected to them. This two-threshold strategy improves robustness to contrast variations while preserving connectivity along elongated branches.

#### b. BRANCH.Seg

We use a U-Net convolutional neural network with a ResNet backbone to segment the dendritic arbor. We train the network to predict the probability that each pixel belongs to the dendritic mask. Because dendritic pixels represent only a small fraction of the image, we use the Generalized Dice loss [36] to compensate for this strong class imbalance during training.

### 3. Results

BRANCH.Seg outperforms the three algorithms we tested on our dataset; see Table I. We do not claim that supervised deep-learning–based segmentation is universally superior to the three alternative approaches. Under our acquisition conditions, it performs best but requires a manually or semi-automatically annotated training set; the other three methods require no training. Notably, TREES delivers very good, often competitive results; see Fig. S1. Because TREES directly enforces a strictly loop-free tree topology, it is less suited to our data, where branch contacts (and apparent cycles) are common.

**FIG. S1.**
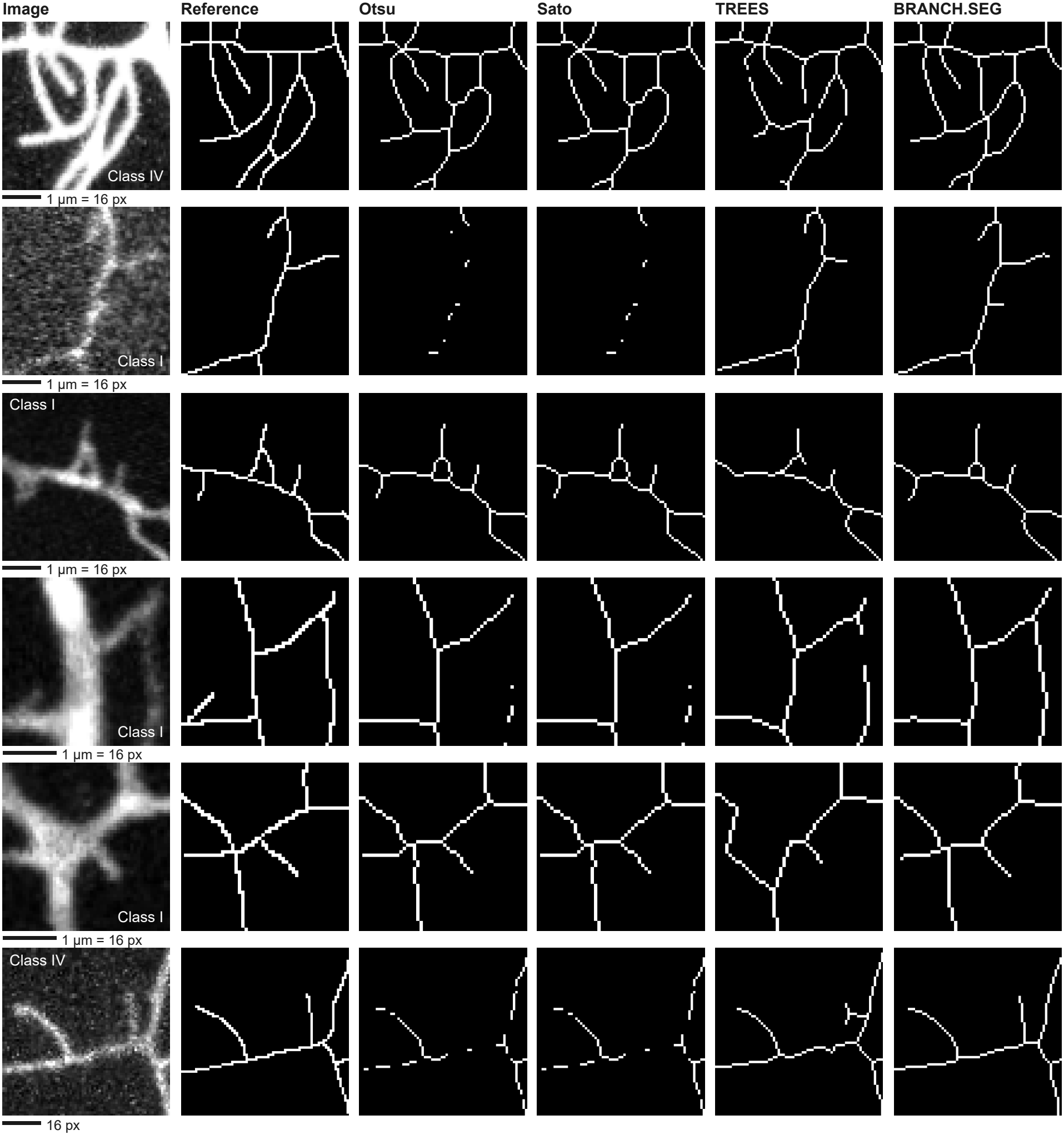
Representative segmentation results. Columns show experimental images, reference skeletons, and results obtained with Otsu, Sato, TREES, and BRANCH.Seg, respectively. Scale bars: 16 pixels (1 *µ*m).

## Section S3: BRANCH.Track

BRANCH.Track uses network connectivity to track branches. We find that BRANCH.Track outperforms a single-particle tracking algorithm when tracking branch tips by using this connectivity information.

BRANCH.Track proceeds in two steps. A bifurcation is a junction where three or more branches meet. A branch base is the portion of an individual branch immediately adjacent to a bifurcation; a bifurcation of degree *d* therefore has *d* branch bases. First, branch bases are tracked using the bifurcation position and the local direction of their associated branch. Second, branch tips are tracked using the established branch base correspondences. For details, see Sec. S3.3. Each tracking step is formulated as a linear assignment problem, solved by minimizing flow cost on a bipartite graph as described in [60] (NetworkX [38] implementation). We compare BRANCH.Track with the state-of-the-art algorithm u-track (version 2.3, run in two dimensions) [40, 41], whose linear-motion model was developed to track particles with rectilinear motion such as the tips of microtubules.

We benchmark both methods on simulated data using *link precision, recall* and *F1-score*, as well as *complete tracks* (CT) and *track fractions* (TF), as defined in [42]; see Sec. S3.1.b. The current implementation of the tracking algorithm works with two-dimensional data, but could easily be generalized to three dimensions without significantly increasing computational complexity.

### 1. Method: dataset and metrics

#### a. Tracking dataset

The data sets are described in Sec. S1. Manual ground-truth annotation is prohibitively time-consuming. We therefore generate synthetic 2D time-lapse sequences by simulating stochastic dendritic tree growth with self-repulsion (benchmark corpus t1-20250921: ten simulations of 300 frames sharing one parameter set and differing by their random seed, with 27,828 ground-truth tip tracks, 146,380 tip detections and 118,552 links; 1,675 of the tracks last at least 20 frames). To reproduce variability between acquisition conditions, we further apply random local elastic deformations and global frame shifts (Fig. S2). Because we aim to benchmark the tracking algorithm independently of segmentation errors, we perform this evaluation directly on skeletonized images. The use of synthetic data provides exact ground truth and is well established for benchmarking tracking methods, including the simulated (SIM) datasets of the Cell Tracking Challenge and dedicated simulation frameworks such as SINETRA [61, 62].

#### b. Evaluation metric

Tracking consists of identifying the correct links between points in two consecutive movie frames.

##### Precision

the probability that a link belongs to the ground truth, given that it was detected by the algorithm

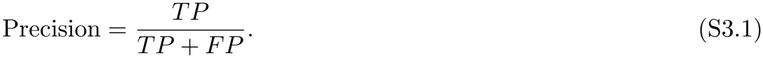

where *TP* is the number of true positives (links in the ground truth detected by the algorithm), *FP* is the number of false positives (links detected by the algorithm but absent from the ground truth).

##### Recall

the probability that a link is detected by the algorithm, given that it belongs to the ground truth

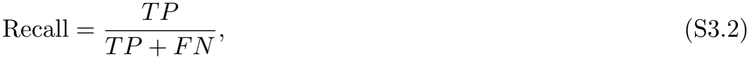

where *FN* is the number of false negatives (links in the ground truth missed by the algorithm).

##### F1-score

The F1-score is the harmonic mean of precision and recall:

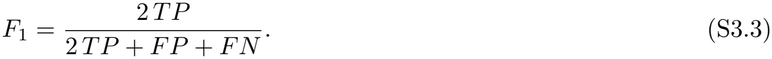

##### Complete tracks [42]

A complete track is a ground-truth track (a chain of points linked through time) reconstructed exactly in a single predicted track. Denoting by *T*_*rc*_ the number of completely reconstructed tracks, *T*_*gt*_ the number of tracks in the ground truth, and *T*_*c*_ the number of tracks predicted by the algorithm,

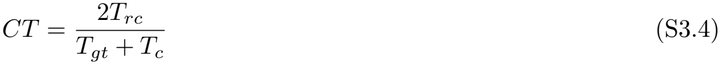

We then define *CT*_min 20_ according to Eq. (S3.4) restricted to the ground-truth and predicted tracks with a lifespan of at least 20 frames (20 min).

##### Track fractions [42]

For each track from the ground truth, we retain the track reconstructed by the algorithm that shares the most links with it. We divide the duration of overlap between these two tracks by the lifespan of the ground-truth track. The average of these fractions over the ground-truth tracks that share at least one link with a predicted track is the track fraction (TF).

More formally, let *T*_GT_ and *T*_Pred_ denote the sets of ground-truth and predicted tracks. For a track *τ*, let *L*(*τ*) be its lifespan (number of frames), and let 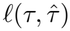 be the number of time steps (links) that are shared by *τ* And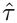. For each *τ ∈ T*_GT_, we select the predicted track with maximal shared overlap,

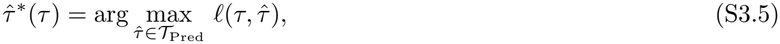

and define the per-track fraction

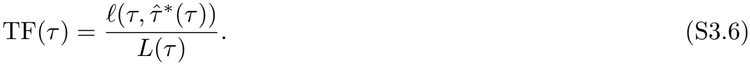

The track fraction score is then

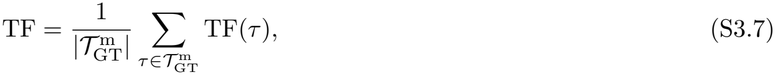

where 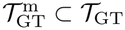 is the set of ground-truth tracks with 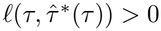.

We then define TF min 20 according to Eq. (S3.7) restricted to ground-truth tracks with a lifespan greater than 20 time frames(this filter applies to the ground-truth tracks only; predicted tracks are not filtered).

### 2. Choice of the benchmark method: u-track

Trajectory reconstruction in u-track [40, 41] follows a two-step assignment procedure formulated as bipartite graph matching. In the first step, particle detections at frame *t* are linked to those at frame *t*+1 by solving a linear assignment problem that minimizes the cost of associating detections with existing track heads, where the cost is defined by the predicted displacement and uncertainty of the motion model. This yields short, gap-free track segments. In the second step, the tracker re-associates these segments across longer time intervals to close gaps caused by missed detections, temporary occlusions, or particles leaving the focal volume. This produces continuous trajectories. Kalman filters guide both levels of assignment by estimating the probability distribution of each particle’s next position. The motion models can be adapted dynamically to different regimes—Brownian diffusion, persistent directed motion, or heterogeneous switching between them—allowing the tracker to accommodate the stochastic growth, pausing, and shrinkage of microtubule plus-ends.

#### Configuration

We ran the u-track 2.3 code (MATLAB R2021b) through its default tip-tracking script, `scriptTrackGeneral_Tips.m`, unmodified, which calls `trackCloseGapsKalmanSparse` in two dimensions. Both trackers received the same per-frame tip detections (the tips of the synthetic skeletons), so the comparison measures linking only. Frame-to-frame linking used the random/directed switching motion model with the linear-motion Kalman filter (`costMatRandomDirectedSwitchingMotionLink`): search radius between 6 and 25 pixels, set to 3 standard deviations of the predicted position (`brownStdMult` = 3), with the local-density expansion of the search radius for isolated particles over a 5-frame window. Gap closing (`costMatRandomDirectedSwitchingMotionCloseGaps`) allowed gaps of at most 5 frames between track segments of at least 2 frames (segments of at least 5 frames are classified as linear or random), with a search radius between 6 and 12 pixels, Brownian and linear scaling exponents of (0.25, 0.01) and (1, 0.01), a maximum angle of 180^*°*^ between the two segments, a gap penalty of 10^4^ per additional frame of disappearance (so that only one-frame gaps are closed in practice) and no merging or splitting. These are the default values of the script; they were not tuned on the benchmark, and each sequence was run once. u-track discards tracks made of a single detection (23,893 of the 146,380 detections).

For the branch bases shown in Fig. 2(b) of the main text, u-track was run on the bifurcation positions of that recording through its script `scriptTrackGeneral_Nodes.m`, unmodified: the same cost functions with the Brownian motion model only (no linear-motion Kalman filter), a search radius between 6 and 12 pixels for both linking and gap closing, gaps of at most 5 frames, a gap penalty of 1.5 and no merging or splitting. This run illustrates Fig. 2(b); it is not part of the benchmark, which compares tip tracking only.

#### Results

Our benchmark, u-track, provides a baseline for particle and feature tracking; see Table II. However, in our hands, its moderate link precision indicates a non-negligible rate of spurious associations, which can propagate over time and lead to track fragmentation, identity switches, or premature track termination. These effects are particularly detrimental for long-lived trajectories, as reflected by the zero complete-track score for tracks of at least 20 frames (CT_min 20_). The zero CT_min 20_ score indicates that, although individual links may be correctly identified, spurious associations or missed links accumulate over time and prevent the exact reconstruction of extended ground-truth tracks. These limitations motivate a new tracking method.

### 3. BRANCH.Track: incorporating tree structure into the tracking

#### Setup

We consider a time-lapse of a growing branched network with frames numbered from 1 to *F*. We convert the skeletonized mask of the branch network into a graph using the skan [37] and NetworkX libraries [38]. In each frame, the network is represented by a graph (*N*_*f*_, *S*_*f*_)_*f≤F*_, where *N*_*f*_ is the set of vertices of the graph, and is the union of the sets of bifurcations *J*_*f*_ and branch tips *T*_*f*_. The edges of the graph represent branch segments, which we denote by (*S*_*f*_)_*f≤F*_,

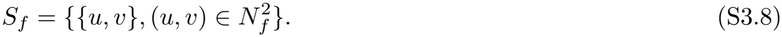

The coordinate function *c* :{*u, v}∈ ∪*_*f*_ *S*_*f*_*↦*(ℝ^2^) ^ℕ^ associates each edge of a graph with the list of pixel coordinates along the path linking its two endpoints. We represent each branch incident to a bifurcation by a separate branch base so that individual branches can be tracked when bifurcations slide or temporarily merge, making correspondence based on bifurcation position alone ambiguous. We denote by *b*_*uv*_ the branch base at bifurcation *u* associated with the segment leading to *v, v ∈* nei(*u*), where *u ∈ J*_*f*_ and nei(*u*) is the set of the neighbours of a vertex *u*: nei(*u*) = {*v ∈ N*_*f*_, {*u, v*} ∈ *S*_*f*_ *}*. The node set is *N*_*f*_ = *J*_*f*_ ∪*T*_*f*_, whereas *B*_*f*_ contains branch bases, with one element for each branch incident to a bifurcation.

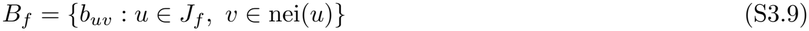

#### Assignment problem

For *f < F*, we aim to establish links between points of *N*_*f*_ and of *N*_*f*+1_ that represent the same part of the neuron. The resulting chains of links through time form the tracks we seek. We want to match each element of

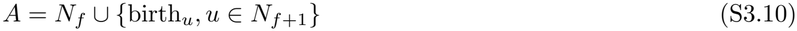

to exactly one element of

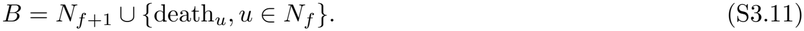

This is known as a balanced assignment problem as both sets have the same cardinality [63, 64]. We solve this problem by finding a minimum-weight matching on a bipartite graph with the network simplex algorithm [60] (implementation by NetworkX [38]). The weight for matching *u ∈ A* with *v ∈ B* is denoted by *g*(*u, v*) and depends on the context. When *u* is birth or *v* is death, the weight is set to a tunable parameter of the algorithm, *w*_*b*_(*w*_*b*_ = 0.3 for branch bases and *w*_*b*_ = 0.7 for tips; all weights are rescaled to integers in [0, 1000] before the assignment is solved).

#### Tracking of branch bases

Branch bases are linked from frame to frame with the following weight function: for (*b*_1_, *b*_2_) *∈ B*_*f*_ *× B*_*f*+1_,

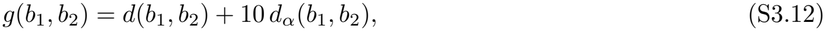

if *d*(*b*_1_, *b*_2_) *< d*_max_ = 30 and *d*_*α*_(*b*_1_, *b*_2_) *< α*_max_ = 2*π/*3, and *g*(*b*_1_, *b*_2_) = ∞ otherwise; *d*(*b*_1_, *b*_2_) is the Euclidean distance between the two branch bases and

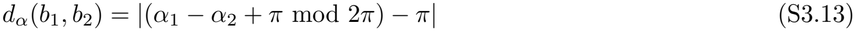

is the difference between *α*_1_ and *α*_2_, the angles that the branch bases make with the normal.

#### Tracking of branch tips

Branch-tip tracking uses network connectivity and the tracked branch bases. We define

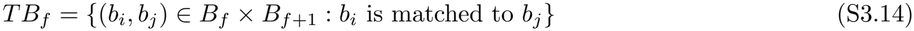

such that *b*_*i*_ and *b*_*j*_ were linked in the previous step.

For (*t*_*i*_, *t*_*j*_) *∈ T*_*f*_ *× T*_*f*+1_, we define the linking weight as

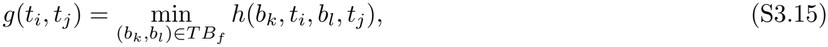

if *d*(*t*_*i*_, *t*_*j*_) *< d*_*max*_ = 48 pixels and *d*_*α*_(*t*_*i*_, *t*_*j*_) *< α*_*max*_ = *π/*2; and *g*(*t*_*i*_, *t*_*j*_) = *∞* otherwise.

For (*b, t*) *∈ B*_*f*_ *×T*_*f*_, we denote by *p*(*b, t*) the shortest path linking *b* to *t. h*(*b*_*k*_, *t*_*i*_, *b*_*l*_, *t*_*j*_) is then defined as follows: if *p*(*b*_*k*_, *t*_*i*_) contains another element of *TB*_*f*_, or *p*(*b*_*l*_, *t*_*j*_) contains another element of *TB*_*f*_,

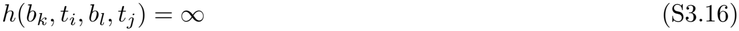

Otherwise, we denote by *A* (resp. *B*) the set of the coordinates of the pixels that belong to *p*(*b*_*k*_, *t*_*i*_) (resp. *p*(*b*_*l*_, *t*_*j*_)). We denote by *A ⊂ B* the set of elements of *A* that are less than *d*_tol_ = 5pixels away from an element of *B*.

We use a distance tolerance *d*_tol_ (here *d*_tol_ = 5 pixels) to decide when two points, one in *A* and one in *B*, are considered to correspond: a point *a ∈ A* is said to be matched by *B* if there exists *b ∈ B* such that *∥a − b∥ < d*_tol_ (Euclidean distance in the image plane). We denote by *d*(*x, S*) = min_*s∈S*_ *∥x − s∥* the distance from a point *x* to a set

*S*. We then define

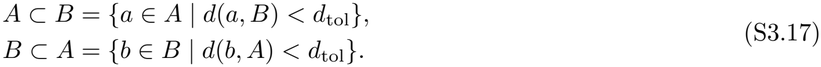

We then define:

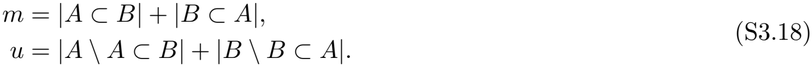

Here, *m* counts points that have a counterpart within *d*_tol_ (in either direction), while *u* counts the points left unmatched.

We define the dissimilarity score

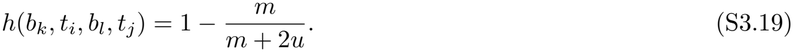

where the factor 2 increases the penalty associated with unmatched points, so *h* is small when most points in *A* and *B* lie within *d*_tol_ of each other, and approaches 1 when no points can be matched.

**FIG. S2.**
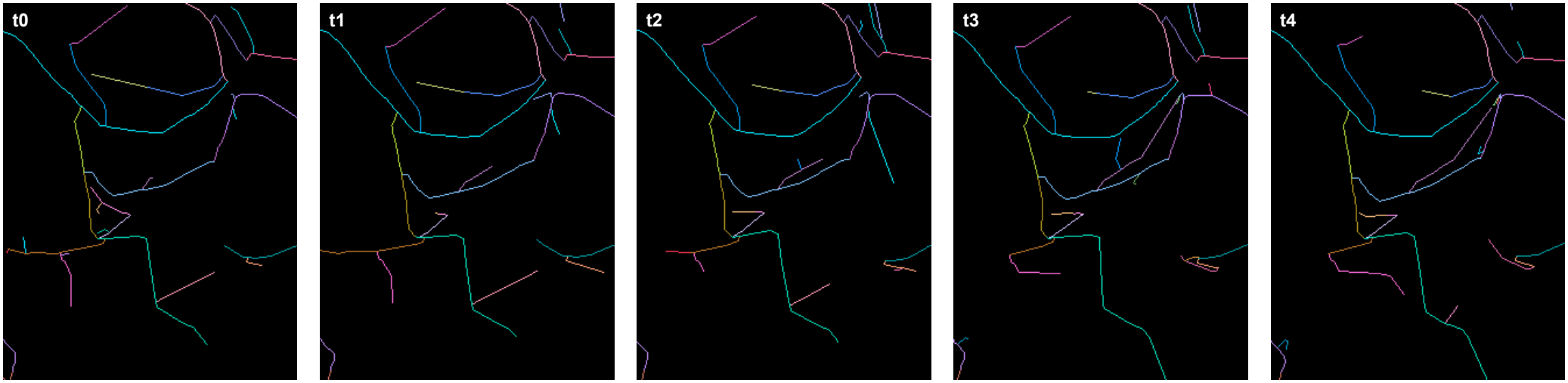
Example of synthetic benchmark data used for the tracking comparison. Each color corresponds to a branch.

### 4. Results

BRANCH.Track consistently outperforms u-track across all tracking metrics reported in Table II, with particularly pronounced gains at the link level. The most significant improvement is observed for link precision, which increases from 0.67 to 0.95, indicating a strong reduction in spurious links and false positive associations. Link recall also improves, from 0.61 to 0.75, but to a lesser extent: BRANCH.Track recovers more true associations with markedly higher selectivity. As a consequence of this asymmetric gain—dominated by precision rather than recall—the link (*F*_1_) score is substantially increased.

These improvements at the link level propagate to the track-scale metrics. The higher precision directly limits track fragmentation and identity switches, leading to a strong increase in the fraction of completely reconstructed tracks (CT). Similarly, the increase in track fraction (TF) reflects longer temporal overlaps between predicted and ground-truth trajectories. The advantage of BRANCH.Track remains clear when focusing on long-lived tracks (min20), highlighting its robustness over extended durations, where false positive links are particularly detrimental to track continuity.

## Section S4: BRANCH.Bud: new branch detection

The task consists of detecting the appearance of new branches. We formulate the problem as a segmentation task that detects new branches by comparing several consecutive frames. Similar methods were proposed in [49] and [51] to detect cell divisions by segmenting 3D+time data. The appearance of new branches is detected using a deep convolutional neural network (U-Net) trained with supervision, as in [51]. Local elastic deformations and branch elongations make the task non-trivial. Deep-learning-based detection of new branches outperforms detection based on the tracking algorithm presented in section S3 (we retain new branch tracks for which the branch is smaller than 1.7*µm* ~ 27 pixels), which is equivalent to comparing neuronal structure in consecutive time frames.

### 1. Dataset and evaluation metric

The validation set consists of 26 annotated clips of 11 consecutive frames taken from experimental movies, with 306 annotated branch-initiation events scored at a single transition per clip. A detection is a connected component of the predicted mask (probability above 0.5, area above 11 pixels); components overlapping the soma or farther than 20 pixels from the skeleton are discarded. A detection counts as a true positive when it overlaps an annotated event; precision, recall and *F*_1_ are computed on the counts pooled over the 26 clips (BRANCH.Bud: 231 true positives, 35 false positives, 75 false negatives; BRANCH.Seg+Track: 156, 298 and 148). The data sets are described in Sec. S1.

### 2. Method

#### a. Benchmark method: BRANCH.Seg+Track

The baseline infers branch births from the outputs of BRANCH.Seg and BRANCH.Track alone. Each frame is segmented and skeletonized (Sec. S2), branch tips are tracked (Sec. S3), and every tip track that starts at frame *t* + 1 is a candidate birth. To retain only nascent branches, a candidate is kept when the branch carrying the new tip is shorter than 1.7 *µ*m (27 pixels) at *t* + 1; candidates on the soma are discarded. The pixels of the retained branch form the detection, which is scored exactly like a BRANCH.Bud detection. The baseline therefore inherits every segmentation fluctuation and tracking error: a short spurious skeleton segment, or a tip that is lost and re-detected, produces a false birth, whereas a genuine bud whose tip is linked to an older track is missed.

#### b. BRANCH.Bud method

BRANCH.Bud receives two consecutive registered frames, *t* and *t* + 1, as the two input channels of a U-Net with a ResNet encoder, and predicts for every pixel of frame *t* + 1 the probability that it belongs to a branch absent from frame *t*. The network is trained with supervision on manually annotated frame pairs in which the pixels of each nascent branch are labelled. At inference the probability map is thresholded at 0.5; each connected component of at least 12 pixels that lies within 20 pixels of the skeleton and outside the soma is one candidate branch-initiation event, located by the component and dated by the frame pair. No tracking is involved, so the detector is insensitive to the identity switches and fragmented tracks that affect the baseline.

### 3. Results

Figure 3(c) of the main text gives the scores on the 26 annotated clips (306 annotated events). Relative to the BRANCH.Seg+Track baseline, BRANCH.Bud divides the number of false detections by more than eight (298 to 35) and halves the number of missed events (148 to 75), raising the precision from 0.34 to 0.87, the recall from 0.51 to 0.75 and the *F*_1_ score from 0.41 to 0.81. The gain follows from the failure modes of the baseline: a birth inferred from tracking requires both a correct skeleton and a correctly initiated track, whereas the detector reads the appearance of a branch directly from the pair of images. The 19 clips taken from recordings absent from the training corpus give similar scores (0.88, 0.76 and 0.82), so the result is not driven by the 7 clips whose recordings also contributed training data. Recall remains the weaker term: one annotated event in four is still missed, which sets the current limit of the detector.

## Section S5: BRANCH.Age

In images of dynamically growing trees, the local age at a point in the structure is the time elapsed since that point (or segment) first appeared during growth. If a point *P* in the tree structure was created at time *t*_*P*_, and the current observation time is *t*, then the local age *A*_*P*_ at that point is:

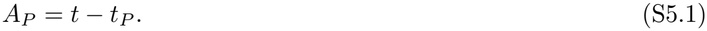

We benchmark our approach against a naive approach in which age is computed by comparing the masks of consecutive frames. The benchmark runs on sparse data generated by the branch-tracking method presented in Sec. S3. The deep-learning-based method outperforms the naive method on both the artificial and real test datasets; see Table III. The error of the naive approach increases significantly for large ages.

### 1. Datasets and evaluation metric

The data sets are described in Sec. S1.

#### a. Artificial dataset

We simulate artificial data to obtain neuronal masks with a precisely known age for each pixel. We then paint these masks with a conditional generative adversarial network (GAN). Conditional GANs are commonly employed for artificial dataset generation. This network uses supervised learning on paired datasets.

We adopted the multimodal image-to-image translation approach of Zhu et al. [52] to generate synthetic images spanning the variety of acquisition styles observed across neuronal movies. The method allows a single input mask to generate images with different appearances through a latent representation, rather than producing a single deterministic output for each mask. It also provides a well-established implementation and hyperparameters that yielded stable training on our data. We used the authors’ publicly available code with only minimal modifications.

#### b. Experimental dataset: ground truth

Our ground-truth dataset for real image sequences was generated using BRANCH.Track. This yielded a subset of well-tracked branches. Along the well-segmented branches, we defined a local age as follows. For a branch tracked over a specified period, the age of the parts of the branch that have a minimal age (appeared after the start of the track) can be estimated. A substantial number of tracks last longer than 64 minutes, so we have annotations covering the whole range of age estimation. The estimated ages are integer numbers of frames.

#### c. Evaluation metric

We select pixels with nonzero reference age and pool them across all movies in each evaluation dataset before computing age counts and errors. Reference ages above 64 frames are clipped to 64, so category 64 includes all reference ages of 64 frames or more. Network predictions are restricted to [0, 64] frames. For each reference age *a ∈ {* 1, …, 64*}* after clipping, let *G*_*a*_ be the set of evaluated pixels with reference age *a*, and let *p*_*a*_ = |*G*_*a*_|. We first compute the mean absolute error within each age category:

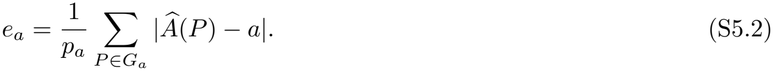

The evaluation WMAE gives equal weight to all 64 reference ages, irrespective of the number of pixels in each category:

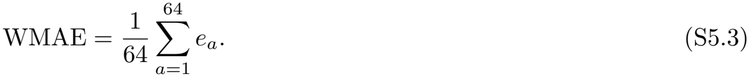

The metric is expressed in frames. Here *Â* (*P*) is the predicted local age at pixel *P*. Pixels outside the neuronal mask are excluded. The displayed formula assumes that all 64 reference ages are represented in the pooled evaluation set. If some ages are absent, the code averages equally over the age categories present. The training loss uses weights computed from each batch, as specified below.

### A. Method

#### a. Benchmark method: Propagation

As a baseline, we estimate the local age by directly propagating information through the sequence of binary segmentation masks.

Given a sequence of binary masks representing a dynamically growing tree over time, the local age at a pixel can be estimated by measuring the time since its most recent transition from unoccupied to occupied, provided it has remained occupied up to the current frame. At each time *T*, we define a set of segmentation maps *M*_*t*_(*x, y*) = 1 if the pixel (*x, y*) is occupied by the tree segmentation, and 0 otherwise. We then create a set of age maps *A*_1_(*x, y*) of the same size as the images and initialized to NaN. We then iterate through the mask sequence from *t* = 1 to the current time *T*, defining, for each pixel (*x, y*), that *A*(*x, y*) = NaN if *M* (*x, y*) = 0, and the local age is then given by Eq. (S5.1) where *t*_*P*_ (*x, y*) is the most recent time at which the pixel changed from unoccupied to occupied in the mask sequence.

The propagation approach relies exclusively on frame-to-frame pixel comparison. It is therefore sensitive to segmentation noise, transient false negatives, and small topological fluctuations of the mask. Errors accumulate over time, leading to a systematic overestimation of age resets and a rapid loss of accuracy at large ages, particularly in thin or weakly contrasted branches.

#### b. BRANCH.Age method

A 2D+time volume of the movie is fed to a U-Net with a ResNet backbone and 64 input channels, with one channel per successive time point. The neural network is trained to perform a pixel-wise regression of the local age of the neuron. Because the neuronal mask is already available (Sec. S2), we restrict the regression to pixels within this mask.

##### Training loss

For the current batch, let *A*(*P*) be the reference age at pixel *P*, let *Â* (*P*) be its predicted age, and define the selected pixels as ℳ_batch_ = {*P* : *A*(*P*) *>* 0}. Pixels with nonpositive reference age are excluded. Let 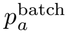 count selected pixels with reference age *a*, and let 𝒜_batch_ contain the reference ages present among these pixels. With *ε* = 10^*−*7^, define 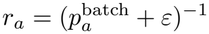. Each selected pixel receives the normalized weight

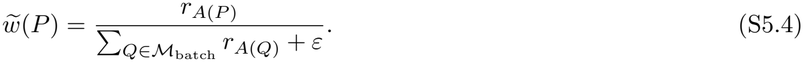

The training loss sums the weighted squared errors over selected pixels:

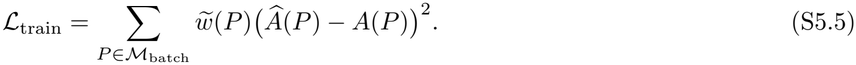

Neglecting the numerical stabilization terms, the total weight of each reference age category is 1*/* |𝒜_batch_ |. The loss is therefore a mean squared error averaged equally across the reference ages present in the batch.

##### Training dataset

Annotations of local age are sparse and mostly contain short-lived branches. To overcome this issue, we used the generative adversarial network from [52] to produce realistic synthetic datasets for training a model to estimate local age.

Training a neural network on synthetic data has been successfully applied to bacterial [65] and blood vessel segmentation [21].

### 3. Results

## Section S6: BRANCH.Cut: loop opening

### 1. Dataset and evaluation metric

#### Dataset

We evaluated BRANCH.Cut on the same 19 annotated frames from seven experimental recordings as the segmentation benchmark (Sec. S1). These comprise 15 frames of Class I neurons and four frames of Class IV neurons. Across these frames, the reference masks contain 188 pixels labelled as contacts, and the BRANCH.Cut outputs, computed with the released BRANCH.Age model on the skeletons of these frames, contain 223 connected components labelled as cuts.

For evaluation, we skeletonize each reference mask after retaining the arbor (label 1) and soma (label 2). Label 3 marks the reference contacts. In each BRANCH.Cut output, we join the soma pixels (label 3) to their centroid with rasterized straight lines. We then skeletonize the output and retain the arbor (label 1) and soma (label 3). Label 2 marks the predicted cuts.

#### Metric

We quantify topological error by comparing shortest path distances along the reference and predicted skeletons. We represent each skeleton as a pixel graph, with edge lengths equal to the Euclidean distances between connected pixels [37]. In each frame, we sample 1000 distinct reference skeleton pixels with label 1 without replacement, using random seed 12345. Both methods are evaluated on the same probes. We match each reference probe *p* to the nearest predicted skeleton pixel *m*(*p*) in Euclidean distance and reject the match if that distance exceeds 5 pixels.

We form every unordered pair of distinct probes within each frame. For a pair with two accepted matches and finite shortest path distances in both graphs, the absolute distance error is

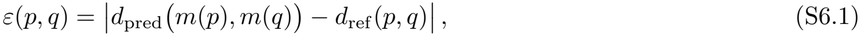

where *d*_ref_ and *d*_pred_ are shortest path distances in pixels. An incorrect cut can reroute shortest paths and increase the distance error.

We pool the pairs with two accepted matches and finite distances across the 19 frames. Let *Q* denote this pool for a given method. To evaluate local topology, we retain the pairs with a reference distance of at most 50 pixels,

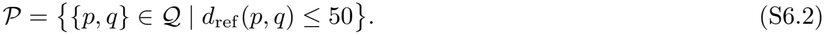

For each method, we partition the range of retained reference distances into 50 bins of equal width, including the upper endpoint in the final bin. For each bin *b* with distance interval *I*_*b*_, let

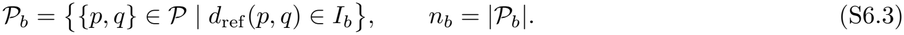

Let *ℬ* be the set of occupied bins. For each *b ∈ ℬ*, the mean absolute error is

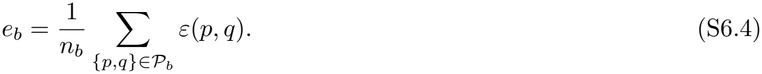

The normalized weight of each pair in bin *b* is inversely proportional to the number of pairs in that bin,

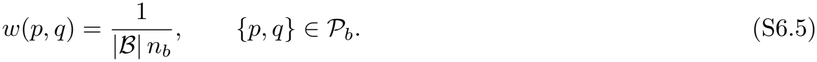

Each occupied bin thus has the same total weight, and the weighted mean absolute error is the mean of the bin errors,

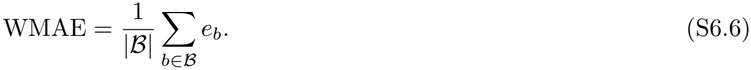

Such a metric is related to the path-difference metric introduced for comparing phylogenetic trees [66]. Both approaches quantify topological differences by comparing path lengths between corresponding pairs of points in two trees. The original path-difference metric compares distances between labeled taxa and combines their differences using an (L2) norm. Here, we instead compare shortest-path distances between corresponding skeleton pixels using their absolute difference and restrict the analysis to local pairs separated by at most 50 pixels in the ground-truth tree. This adaptation focuses the metric on local topological errors caused by opening a loop at an incorrect position.

### 2. Method

#### Benchmark method

*TREES* The TREES toolbox was introduced in Sec. S2.2.a. By construction, it relies on a minimal spanning tree to construct a loop-free skeleton from the outset.

*Temporal stability* Let *A*(*P, t*) and *R*(*P, t*) be the local age and local persistence estimated by BRANCH.Age at point *P* and time *t* (Sec. S5). A zero estimate indicates a missing value. We replace zero estimates by + *∞* before computing temporal stability

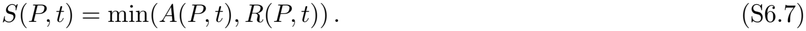

#### Graph construction

We convert the segmented neuronal skeleton into a graph. Each edge stores the coordinates of the skeleton pixels it represents. We connect selected vertices within the soma to the soma centroid by edges of zero length and exclude cycles contained entirely within the soma.

#### Cycle opening using temporal stability

At the start of each pass, BRANCH.Cut computes a minimum cycle basis weighted by edge length using NetworkX [38, 54]. Candidate cut points lie along skeleton edges. Graph vertices and edges whose endpoints both lie within the soma are excluded. BRANCH.Cut skips cycles with multiple candidate cut points that all have the same temporal stability. Across the eligible cycles, it selects the candidate cut point with the lowest temporal stability, opens the skeleton at that point, and removes the corresponding edge from the working graph. BRANCH.Cut recomputes the minimum cycle basis after each cut and ends the pass when no eligible cycle remains. It reconstructs the graph from the updated skeleton after each pass and performs three passes by default.

#### Cycle opening using network geometry

For the final pass, BRANCH.Cut computes one shortest path *π*_*ij*_ for each connected pair of branch tips *i* and *j*, using edge lengths as distances. The cut score of edge *e* counts the selected paths that use it,

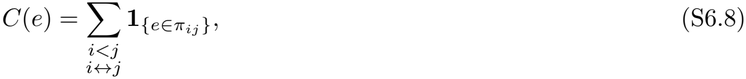

where *i↔ j* indicates that the tips are connected. Each candidate cut point inherits the cut score of its edge. In this pass, BRANCH.Cut also considers cycles with identical cut scores at all candidate points.

### 3. Results

BRANCH.Cut yielded a lower WMAE than TREES on the annotated frames (4.62 against 11.44 pixels; Fig. 5(c) of the main text).

In Fig. 5(c) of the main text, the shaded bands are 95% intervals of the mean error of each bin, obtained by drawing the seven recordings with replacement 10,000 times, each with all its frames, and recomputing the pooled mean of each bin. The WMAE of one recording is Eq. (S6.6) computed on the pairs of the frames of that recording; the value over all frames pools the pairs of the 19 frames and is not the mean of the seven recordings. The value given under each region of Fig. 5(d) is Eq. (S6.6) computed on the pairs whose two probes lie inside the region; it rests on few pairs and depends on the region. Only the reference distance of a pair is limited to 50 pixels: its error is not, and a skeleton that lacks a connection can give errors of several hundred pixels. TREES stores no cut. To mark where it leaves a loop open, we follow the loop that the annotated contact closes in the reference skeleton, match each of its pixels to the nearest pixel of the TREES skeleton within 5 pixels, and mark the place where the path along the TREES skeleton between two successive matched pixels exceeds the length along the loop by more than 20 pixels.

